# Cadmium exposure induces Alzheimer’s disease-associated pathology in human cerebral organoid-derived cultures

**DOI:** 10.64898/2026.12.04.771431

**Authors:** Khanh Tran, Luyao Feng, Rachit Shah, Margareta Kurkela, Tony Tuck, Julia Tcw, Elaine T. Lim, Yingleong Chan

## Abstract

Environmental exposure to cadmium (Cd), a neurotoxic heavy metal, has been associated with Alzheimer’s disease (AD). However, the molecular mechanisms through which Cd contributes to AD remain understudied. Here, bulk RNA sequencing identified 4,445 upregulated and 638 downregulated genes when comparing CdCl_2_-treated with ZnCl_2_-treated samples. We identified differentially expressed genes primarily involved in responses to toxicity, cell death, metal detoxification and DNA damage repair. We also compared the results against the Genome-Wide Association Study (GWAS) catalog and identified enrichment in genes associated with AD, Amyotrophic Lateral Sclerosis (ALS) and other diseases. Notably, we performed single-cell RNA sequencing, which confirmed the bulk RNA sequencing findings, and identified distinct, cluster-dependent transcriptional signatures associated with AD and ALS. We then assessed AD hallmark biomarkers through flow cytometry and observed an elevation in both monomeric and aggregated Aβ, as well as tau protein phosphorylated at sites 181 and 217. Besides intracellular assessment, we measured secreted Aβ and pTau217 in the conditioned media and observed a decrease in the secreted Aβ42/40 ratio, along with an increase in the pTau217/Aβ42 ratio. Additionally, in a conditioned media multiplex ELISA screen for 24 targeted AD-associated cytokines and chemokines, we detected a marked decrease in CCL2 concentration upon CdCl_2_ exposure compared with untreated or ZnCl_2_-treated samples. Furthermore, we performed a high-throughput proteomic screen and observed increased expression of several proteins, including PAI-1 and MMP-1, which have been implicated in AD. Collectively, these findings demonstrate that Cd exposure directly activates AD molecular pathology and presents a scalable approach in modeling disease-associated toxic exposures with human *in vitro* systems for development of disease therapies.

## Introduction

Alzheimer’s disease (AD) is a leading cause of dementia worldwide and presents a major and growing public health challenge^1^. With an aging global population, the prevalence and societal burden of AD are projected to rise substantially, underscoring the pressing need to better understand disease mechanisms and identify modifiable risk factors to advance the development of effective therapeutic strategies^2^. Despite efforts to develop disease-modifying therapies targeting diverse pathological mechanisms, currently available treatments provide limited clinical benefit without halting or reversing disease progression. The lack of effective disease-modifying therapies underscores gaps in our understanding of AD pathogenesis and the need for continued research.

AD is a progressive neurodegenerative disorder influenced by both genetic and environmental factors^3^. Genetic contributors, such as those within the APOE locus, significantly alter disease susceptibility^4,5^. Environmental factors such as smoking, diet and exposure to toxins may also contribute to disease onset and progression^6,7,8^. Pathological hallmarks of AD are characterized by the accumulation of amyloid-beta (Aβ) plaques and hyperphosphorylated tau neurofibrillary tangles, accompanied by synaptic dysfunction, neuronal loss, and chronic neuroinflammation, leading to cognitive impairment and memory decline^9,10,11,12,13^. Understanding how such environmental exposures influence disease pathology is an important question for understanding AD pathogenesis.

Heavy metal exposure has emerged as a potential environmental contributor to neurodegenerative diseases. Chronic exposure to heavy metals such as lead, mercury, and cadmium (Cd) has been associated with oxidative stress, mitochondrial dysfunction, neuroinflammation, and impaired cognitive function^14,15,16,17^. Among these, Cd is a non-essential, highly toxic heavy metal distributed in the environment through industrial emissions, contaminated food sources and tobacco smoke^18,19^. Cd can cross the blood-brain barrier and accumulates in neural tissue, where it disrupts cellular homeostasis by mimicking divalent cations and entering cells through calcium, sodium, and other ion channels^20,21,22^. Upon entry, Cd induces oxidative stress, impairs mitochondrial function, and triggers inflammatory responses, thereby compromising neuronal viability^23,24,25^.

*In vivo*, Cd exposure in mice has been shown to increase Aβ aggregation and tau phosphorylation, accompanied by memory deficits and increased plaque accumulation in the brain^26,27,28^. Consistent with these findings, epidemiological studies have reported that long-term Cd exposure, reflected by elevated Cd levels in blood and urine, is associated with poorer cognitive performance as well as declines in attention and processing speed, suggesting a potential link between Cd exposure and AD-related pathology^29,30^. However, the extent to which Cd directly induces AD-relevant molecular signatures in human neural systems remains unclear.

The use of human cerebral organoids is an effective *in vitro* platform to model aspects of central nervous system (CNS) cellular diversity in a human biological context^31,32,33^. These three-dimensional (3D) organoid models’ key aspects of CNS cellular diversity and spatial organization make them an attractive model for neurodegenerative disease research^34^. More specifically, its cellular diversity enables crosstalk between the major cell types of the CNS, neurons and glial cells, allowing outputs to be measured in a more complex, higher-level system that better recapitulates the complexity of the brain^35^. To enhance experimental scalability and facilitate multi-modal molecular analyses, cerebral organoids can be dissociated into two-dimensional cultures while preserving cell-type diversity^36^. We refer to these dissociated cerebral organoid cultures as dcOrgs. The use of dcOrgs retains the diversity of neuronal and glial cell types and enables the effects of Cd exposure to be tested with high-throughput molecular profiling techniques.

In this study, dcOrgs were exposed to cadmium chloride (CdCl_2_), zinc chloride (ZnCl_2_), or DPBS to investigate Cd-induced effects on AD-relevant molecular phenotypes. DPBS and ZnCl_2_ served as controls to distinguish Cd-specific responses from baseline conditions and effects associated with divalent metal exposure, respectively. Following exposure, integrated transcriptomic and proteomic profiling was performed to characterize the molecular responses to CdCl_2_ (Fig. 1a). We assessed canonical AD biomarkers, including intracellular and secreted Aβ and phosphorylated tau (pTau), and integrated bulk and single-cell RNA sequencing with multiplex protein profiling to characterize Cd-induced changes across transcriptomic and secretomic landscapes. While these approaches provide comprehensive profiling of Cd-induced changes in dcOrgs, which may reflect general neurotoxic stress, we also assessed whether the observed changes are specific to AD-associated molecular pathology. Our findings demonstrate that Cd exposure is associated with changes in molecular processes linked to AD pathology in a human multicellular neural model.

**Figure 1.**
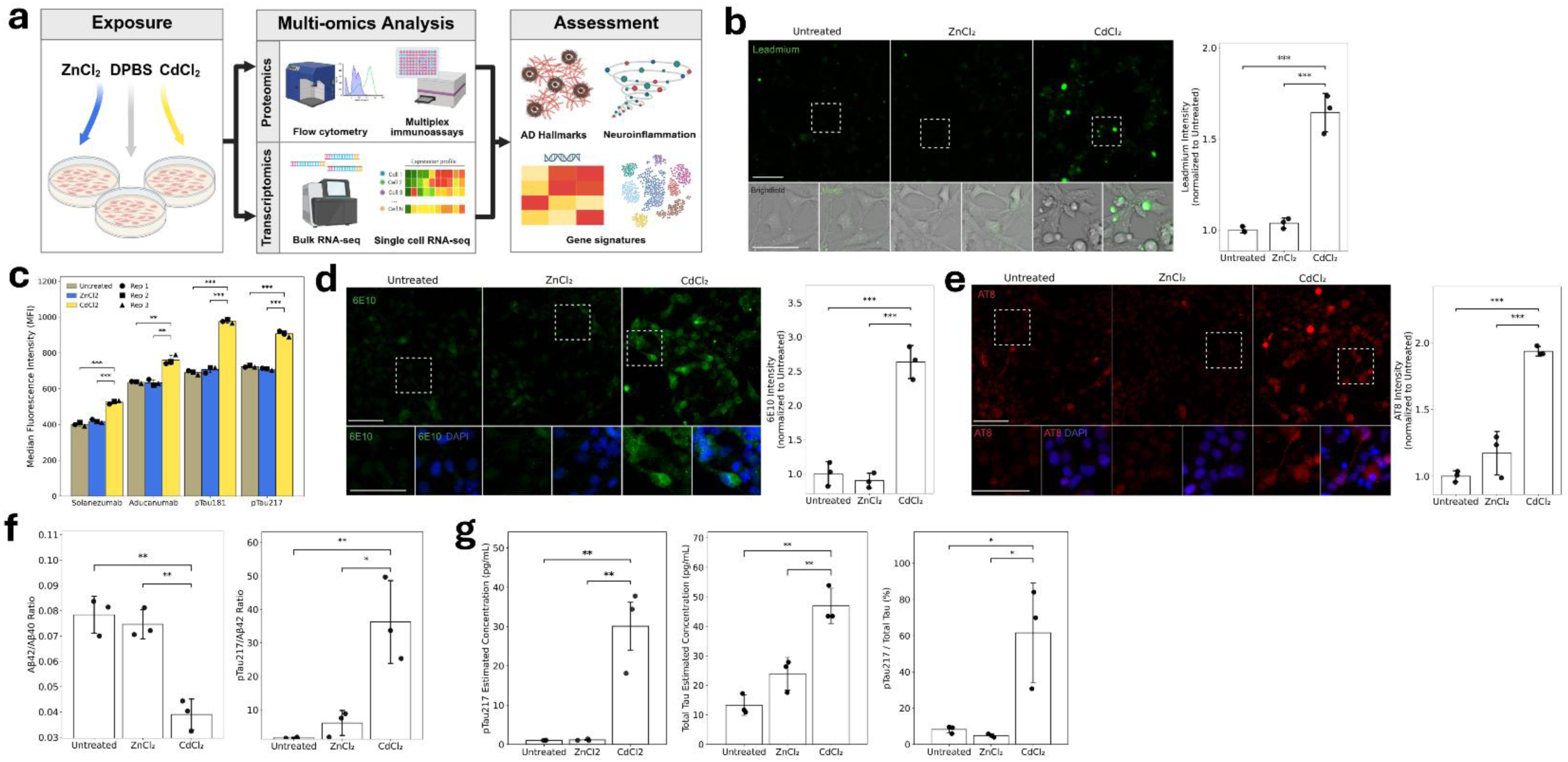
Evaluating CdCl_2_-induced Aβ and tau protein aggregation in dcOrgs a, Schematic of multi-modal experiments following heavy metal treatment in dcOrgs. **b,** Representative images and quantification of Leadmium Green Dye in dcOrgs. Scale bar, 75 μm. **c,** Median Fluorescence Intensity (MFI) of two intracellular markers for monomeric (solanezumab) and aggregated Aβ (aducanumab) and two markers for pTau at sites 181 and 217, measured across three biological replicates. Bars represent mean MFI ratio ± SD. **d-e,** Representative images and quantification of 6E10 (Aβ) **(d)**, AT8 (pTau) **(e)** and DAPI. Inset show 2X image of the marked region for each condition. Scale bar, 75 μm. For **(b)** and **(d-e)**, n = 3 biological replicates, with 6 images per FOV. Statistical significance was determined by one-way ANOVA with Tukey’s multiple-comparison test. **f,** Bar graphs show mean Aβ42/40 ratio, and pTau217/Aβ42 ratio ± SD. **g,** pTau217, total tau concentration in pg/mL, and %pTau217 measured from conditioned media treated with DPBS (untreated), ZnCl_2_, and CdCl_2_. Each dot represents the mean of two technical replicates from one biological replicate. Statistical comparisons were performed using unpaired, two-tailed student’s t-tests. Brackets indicate significant differences between conditions. Asterisks indicate statistical significance of *P-values*: *P* < 1×10^-3^ (***), *P* < 0.01 (**), and *P* < 0.05 (*).

## Results

### AD pathology and cellular stress are elevated by CdCl_2_ exposure

We sought to first identify an appropriate CdCl_2_ concentration for our *in vitro* dcOrgs system that would produce detectable changes in AD-associated molecular markers while maintaining sufficient cell viability for downstream multi-omics assays with transcriptomics and proteomics. dcOrgs were treated with a range of CdCl_2_ concentrations (5.5-55 µM; approximately 1-10 µg/mL), and cytotoxicity was assessed by measuring the proportion of dead cells following the CdCl_2_ exposure (Fig. S1a). We found that CdCl_2_ concentrations up to 33 µM maintained cell viability at or above 80%, whereas higher concentrations substantially reduced cell viability, with viability decreasing to 40% and 63% at 44 and 55 µM, respectively (Fig. S1b). In contrast, ZnCl_2_ did not induce comparable reductions in cell viability (Fig. S1b). Based on these results, we selected 22 µM CdCl_2_, the lowest concentration that produced the desired cellular response while maintaining appropriate cell viability, for subsequent experiments. Intracellular CdCl_2_ levels were confirmed 24 hours post-exposure with epifluorescence imaging and flow cytometry (Fig. 1b and Fig. S2).

We then evaluated the effect of CdCl_2_ exposure on AD-associated molecular pathology using established flow cytometry methods^36,37^. Compared with ZnCl_2_-treated samples, CdCl_2_ exposure significantly increased intracellular abundance of phosphorylated tau species, specifically pTau217 and pTau181 (Fig. 1c, *P* < 1×10^-4^ for both markers across three biological replicates). In addition, CdCl_2_-treated dcOrgs showed elevated intracellular expression of both monomeric and aggregated forms of Aβ (Fig. 1c, *P* = 1×10^-4^ and *P* = 2.1×10^-4^). These findings were further validated by immunofluorescence staining for Aβ. A significant increase in Aβ immunoreactivity was observed in CdCl_2_-treated samples compared with ZnCl_2_-treated samples (*P* = 2×10^-3^) (Fig. 1d). We next examined pTau immunostaining and observed results consistent with those obtained by flow cytometry. Specifically, AT8-positive pTau signal intensity was increased by 2.5-fold in CdCl_2_-treated samples relative to ZnCl_2_-treated samples (*P* = 1×10^-3^) and by 2.4-fold relative to untreated samples (*P* = 1×10^-3^) (Fig. 1e). Together, the immunofluorescence and flow cytometry data indicate that CdCl_2_ exposure induces cytotoxicity and promotes AD-associated molecular alterations in dcOrgs.

### CdCl_2_ alters extracellular AD-associated amyloid and tau biomarkers in dcOrgs

Cerebrospinal fluid (CSF) and plasma amyloid and tau biomarkers are widely used indicators of AD pathology. Decreased CSF and plasma Aβ42/40 ratios correlate with abnormal cerebral Aβ deposition measured by amyloid positron emission tomography (PET)^38^. In parallel, the pTau217/Aβ42 ratio has emerged as a clinically relevant biomarker, with assays measuring this ratio cleared by the U.S. Food and Drug Administration as *in vitro* diagnostic tests for AD evaluation^39^.

To evaluate whether CdCl_2_ exposure influences the above extracellular AD-associated biomarkers, we quantified secreted Aβ species (Aβ38, Aβ40, and Aβ42) in conditioned media 24 hours post-exposure. We observed a significant reduction in secreted Aβ42/40 ratios following CdCl_2_ exposure compared with untreated (*P* = 2×10^-3^) and ZnCl_2_-treated samples (*P* = 1.8×10^-3^; Fig. 1f). Compared with our intracellular flow cytometry data showing increased Aβ42 (Fig. S3), this reduction in secreted Aβ42/40 ratio suggests enhanced intracellular retention and aggregation of Aβ species with CdCl_2_ exposure, resulting in decreased extracellular secretion.

We next examined secreted phosphorylated tau species. CdCl_2_-treated samples exhibited a marked increase in secreted pTau217 relative to untreated and ZnCl_2_-treated samples (Fig. S4). pTau217 is strongly associated with AD pathology and correlates with amyloid deposition and disease progression^40^. Notably, the combination of reduced Aβ42/40 and elevated pTau217 is observed in the CSF of AD patients^41^, indicating that CdCl_2_ exposure induces extracellular biomarker changes consistent with AD-related molecular signatures. In addition, pTau181 levels were significantly increased in CdCl_2_-treated samples compared with untreated samples, whereas pTau262 levels did not differ significantly among three conditions (Fig. S4). The differential responses of pTau181, pTau217, and pTau262 suggest that CdCl_2_ exposure may differentially affect tau phosphorylation at distinct sites. Beyond absolute secreted pTau217 concentrations, the percentage of pTau217 relative to total secreted tau has been proposed as a more informative blood biomarker for longitudinal disease staging, increasing throughout preclinical and early symptomatic phases and correlates strongly with amyloid PET, tau PET, brain volume, and cognitive performance^42^. Using two independent immunoassays to measure total tau and pTau217 from the samples of an independent experiment, we confirmed that secreted pTau217 concentrations increased markedly following CdCl_2_ exposure (Fig. 1g). Estimated total secreted tau concentrations were also higher in CdCl_2_-treated samples, exceeding a 2-fold increase compared with ZnCl_2_-treated samples and a 3-fold increase compared with untreated samples. Accordingly, the estimated %pTau217 following CdCl_2_ exposure increased by approximately 61%, indicating a substantial increase relative to both untreated and ZnCl_2_-treated samples (Fig. 1g).

### CdCl_2_ triggers widespread upregulation of stress, detoxification, and DNA damage response genes

Bulk RNA sequencing analysis revealed extensive transcriptional changes following CdCl_2_ exposure. Compared with untreated samples, CdCl_2_ induced 4,485 upregulated and 584 downregulated protein-coding genes (Fig. S5a, Table S1). In contrast, ZnCl_2_ exposure produced no significant differentially expressed genes (DEGs) relative to untreated samples, supporting its use as a control divalent metal with minimal transcriptomic effects (Fig. S5b, Table S2). Consistent with the CdCl_2_ versus untreated comparison, CdCl_2_ versus ZnCl_2_ analysis identified 4,445 upregulated genes and 638 downregulated genes (Fig. 2a, Table S3). Notably, 4,319 upregulated genes and 531 downregulated genes overlapped between two comparisons, supporting that the CdCl_2_-induced transcriptional response is robust and largely independent of the reference condition.

**Figure 2.**
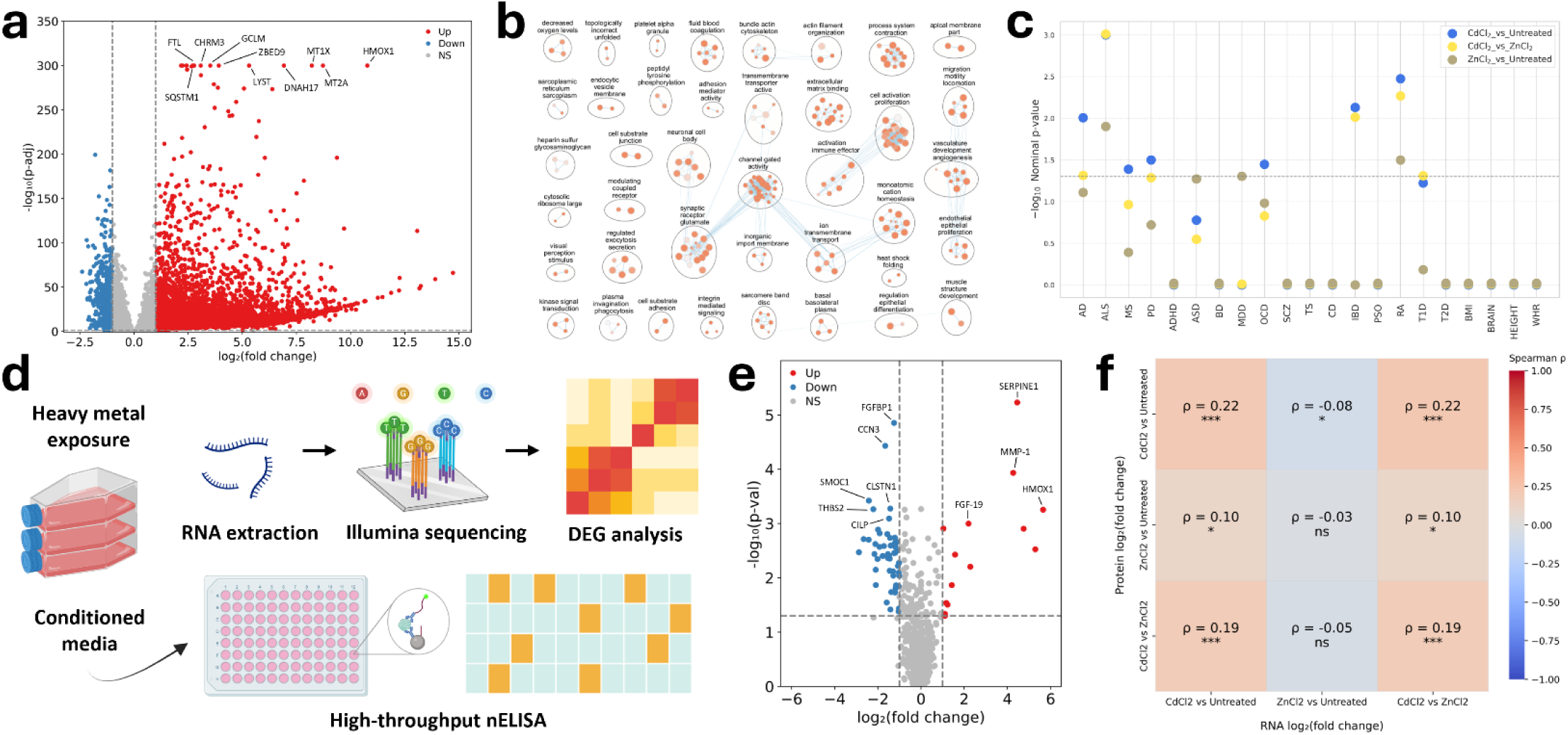
Differential gene expression analysis between CdCl_2_-treated and ZnCl_2_-treated samples a, Volcano plot of DEGs in CdCl_2_-treated versus ZnCl_2_-treated samples. Dashed lines indicate |log_2_ fold change| = 1 and *P* = 0.05; the top 10 significant genes are annotated. **b,** GO enrichment analysis of genes upregulated by CdCl_2_ relative to ZnCl_2_, with terms clustered by functional similarity and colored according to *P*-value. Darker shades indicate higher *P*-values. **c,** GSEA of GWAS-associated disease gene sets across the three pairwise comparisons. Points indicate nominal *P*-values, with the dashed line indicating *P* = 0.05. **d,** Experimental workflow for RNA-seq and high-throughput proteomics. **e,** Volcano plot of differentially expressed proteins in CdCl_2_-treated versus ZnCl_2_-treated samples. Dashed lines indicate |log_2_ fold change| = 1 and *P* = 0.05; the top 10 significant proteins are annotated. **f,** Correlation of protein and RNA log_2_ fold changes for overlapping genes across the three pairwise comparisons. Spearman’s ρ values are shown. Asterisks indicate statistical significance of *P*-values: *P* < 1×10^-3^ (***), *P* < 0.01 (**), and *P* < 0.05 (*).

Among the most significantly upregulated genes, which were *HMOX1, MT2A, MT1X, DNAH17, LYST, ZBED9, GCLM, CHRM3, SQSTM1,* and *FTL*, many of which are implicated in oxidative stress responses, metal ion homeostasis and detoxification, autophagy, and intracellular trafficking^43,44,45,46,47,48,49,50^. The strong statistical significance of these genes further supports robust transcriptional activation induced by CdCl_2_ exposure. Collectively, these findings indicate that CdCl_2_ exposure broadly activates genes involved in cellular stress adaptation, redox balance, protein quality control, and metal detoxification.

Gene ontology (GO) enrichment analysis revealed that CdCl_2_ exposure altered transcripts involved in ion homeostasis, synaptic function, inflammation, vascular response, and cellular stress pathways, whereas these changes were not observed in ZnCl_2_-treated samples (Fig. 2b). The most interconnected and enriched cluster comprised terms related to channel-gated activity, inorganic ion transmembrane transport, and monoatomic cation homeostasis. Among the enriched terms, channel-gated activity showed the strongest representation among DEGs in CdCl_2_-treated versus ZnCl_2_-treated dcOrgs, similar to what was previously reported^51,52^. Another enriched functional group includes synaptic glutamate receptor activity, neuronal cell body, and modulating coupled receptor functions. These terms indicate perturbations in excitatory synaptic signaling, which may contribute to Cd-induced excitotoxicity and neural circuit dysregulation. Additionally, several related enriched GO terms such as activation of immune effector response, cell activation and proliferation, and immune cell adhesion highlight Cd’s ability to trigger neuroimmune and glial activation.

### GSEA of CdCl_2_-induced transcriptional changes reveals an association with AD and other diseases

We performed Gene Set Enrichment Analysis (GSEA) across all three comparisons: CdCl_2_ versus untreated, CdCl_2_ versus ZnCl_2_, and ZnCl_2_ versus untreated, using Genome-Wide Association Study (GWAS) catalog gene sets for neurodegenerative and inflammatory diseases (Fig. 2c, Table S4)^53,54,55^. GWAS AD-associated genes were significantly enriched in CdCl_2_-treated versus untreated samples (*P* = 0.01) and CdCl_2_-treated versus ZnCl_2_-treated samples (*P* = 0.048). CdCl_2_ exposure also perturbed gene signatures with other neurodegenerative diseases, such as Amyotrophic Lateral Sclerosis (ALS) and Parkinson’s disease (PD), as well as inflammatory diseases, including rheumatoid arthritis (RA) and inflammatory bowel disease (IBD).

### High-throughput proteomics screening of CdCl_2_ exposure reveals elevation of stressed induced pathways

To complement the transcriptomic analyses, we collected conditioned media from the same cells used for sequencing and performed a high-throughput proteomic profiling, enabling the detection of up to 1,000 secreted proteins^56^ (Fig. 2d). CdCl_2_ exposure resulted in 14 upregulated and 50 downregulated proteins relative to ZnCl_2_-treated samples (Fig. 2e, Table S5), with a similar pattern observed relative to untreated samples (13 upregulated and 57 downregulated proteins) (Fig. S6a, Table S6). Consistent with the transcriptomic findings, no significant protein changes were detected between untreated and ZnCl_2_-treated samples (Fig. S6b, Table S7).

The majority of the upregulated proteins are associated with cellular stress pathways. PAI-1 (plasminogen activator inhibitor-1) was the most strongly upregulated protein in CdCl_2_-treated versus ZnCl_2_-treated samples and has been associated with AD^57,58^; its elevated level in the CSF has emerged as an early biomarker of AD-related pathology^59,60^. MMP-1 (matrix metalloproteinase-1), another AD associated protein, was also upregulated and has been reported to increase across cortical regions in AD, potentially contributing to blood brain barrier dysfunction^61,62^.

We next examined the relationship between changes in the secretomic and transcriptomic changes (Fig. 2f). Protein and RNA log_2_ fold change showed a weak but significant positive correlation in both CdCl_2_-treated versus untreated samples (ρ = 0.19, *P* = 2.68×10^-6^) and CdCl_2_-treated versus ZnCl_2_-treated samples (ρ = 0.22, *P* = 3.53×10^-6^); whereas no correlation was observed between ZnCl_2_-treated and untreated samples. These findings suggest coordinated transcriptional and secretomic responses to CdCl_2_ exposure.

### Single-cell transcriptomics identifies distinct CdCl_2_-induced cellular states underlying disease-associated transcriptional signatures

To characterize transcriptomic responses to CdCl_2_ exposure at single-cell resolution, we performed scRNA-seq of CdCl_2_-treated, ZnCl_2_-treated, and untreated samples^63^. Pseudobulk differential expression analysis identified 3,395 upregulated genes and 1,300 downregulated genes in CdCl_2_-treated samples compared with ZnCl_2_-treated samples (Fig. S7, Table S8). These scRNA-seq profiles were highly concordant with the bulk RNA-seq results for both CdCl_2_ versus untreated and CdCl_2_ versus ZnCl_2_-treated comparisons (ρ = 0.75, *P* = 3.53×10^-6^; Fig. 3a).

**Figure 3.**
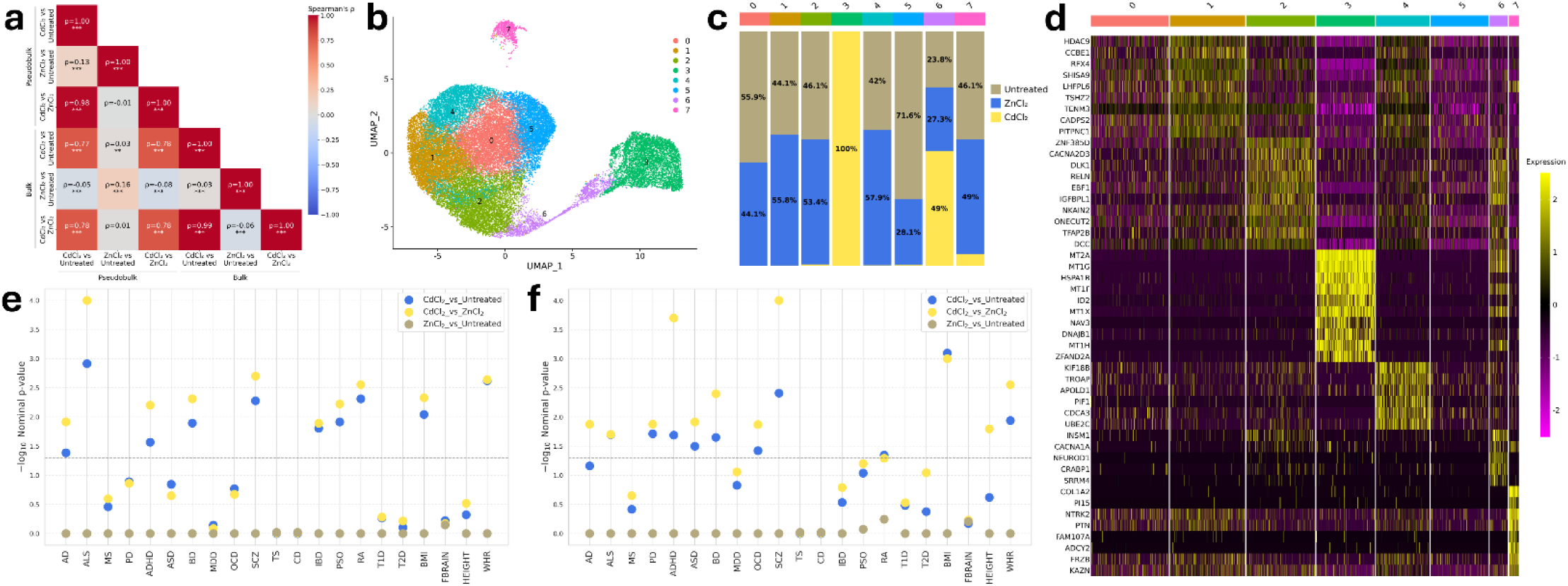
Single-cell transcriptomic signatures associated with neurodegenerative diseases following CdCl_2_ exposure a, Heatmap correlation plots show correlation for overlapping genes between pseudobulk comparisons and bulk RNA-seq comparisons. Spearman’s correlation coefficient ρ and *P*-values are shown for each comparison. **b,** UMAP embeddings of the dataset by Seurat integration method. Cells are colored by cluster number. **c,** Distribution of treatment conditions across Seurat clusters. **d,** Heatmap of top 10 upregulated protein-coding genes in each Seurat cluster. **e,** Dot plot showing −log_10_ nominal *P*-values of GSEA for each gene set across three pairwise comparisons in pseudobulk **f,** Dot plot showing −log_10_ nominal *P* values from GSEA across three pairwise pseudobulk comparisons following exclusion of cluster 3-associated DEGs from CdCl_2_-treated samples.

Unsupervised clustering of cells from all three conditions revealed distinct segregation of CdCl_2_-treated cells, which were predominantly concentrated within clusters 3, 6, and 7 (Fig. 3b). In particular, cluster 3 was composed exclusively of CdCl_2_-treated cells, whereas clusters 0, 1, 2, 4, and 5 composed primarily of untreated and ZnCl_2_-treated cells (Fig. 3c). Analysis of the top 10 upregulated protein-coding genes per cluster revealed marked induction of metal detoxification genes, including *MT1A*, *MT1X*, *MT1G*, and *MT1F* in cluster 3, consistent with the bulk RNA-seq results (Fig. 3d).

Pseudobulk GSEA recapitulated key signals from the bulk RNA-seq analysis, including significant enrichment of AD GWAS genes in CdCl_2_-treated versus untreated (*P* = 0.041) and CdCl_2_-treated versus ZnCl_2_-treated samples (*P =* 0.012), as well as strong enrichment of ALS-associated gene signatures (*P* = 1×10^-3^ and *P* < 1×10^-3^, respectively) (Fig. 3e). Because CdCl_2_-treated cells were detected exclusively in clusters 3, 6, and 7, we next assessed the cluster-specific contributions to disease-associated signatures. Upon excluding cluster 3 from the analysis and restricting the CdCl_2_-treated samples to clusters 6 and 7, ALS enrichment was markedly reduced (*P* = 0.02 for both comparisons) and significant enrichment of inflammatory disease signatures, including IBD, psoriasis (PSO), and RA, was no longer observed (Fig. 3f). These results indicate that cluster 3 contributes substantially to the ALS-associated and inflammatory transcriptional signatures observed following CdCl_2_ exposure. In contrast, exclusion of either 3, 6, or 7 produced only modest changes in AD-associated enrichment, indicating that the AD signal is not driven exclusively by a single CdCl_2_-responsive cluster but instead reflects contributions from all three clusters (Fig. 3f, S8). Collectively, these findings suggest that distinct CdCl_2_-responsive cell populations contribute differentially to neurodegenerative and inflammatory transcriptional programs, with cluster 3 primarily driving ALS- and inflammation-related signatures, whereas AD-associated signatures are distributed across multiple CdCl_2_-enriched populations.

### CdCl_2_ exposure suppresses CCL2 secretion in dcOrgs

Following the transcriptomic analyses, we assessed inflammatory responses in dcOrgs using a multiplex cytokine and chemokine ELISA panel to characterize secreted inflammatory mediators (Fig. 4a, 4e). Upon CdCl_2_ exposure, CCL2 (C-C motif chemokine ligand 2) secretion was reduced (Fig. 4b). At 24 hours post-exposure, CCL2 levels in CdCl_2_-treated samples were 1.4-fold lower than those in ZnCl_2_-treated samples (*P* = 0.037) and 1.9-fold lower than those in untreated samples (*P* = 7.5×10^-3^). Given that CCL2 is a key chemokine involved in monocyte and macrophage recruitment^64^, its reduction may signal a potential impairment in initiating inflammatory responses under CdCl_2_ stress, though the underlying mechanisms remain unclear. In contrast to a previous report, CdCl_2_ has been shown to increase CCL2 expression in U-87 MG glioblastoma cells via activation of MAPK, PI3K/Akt, and PKC signaling pathways^65^, highlighting a potentially context-dependent response to Cd exposure.

**Figure 4.**
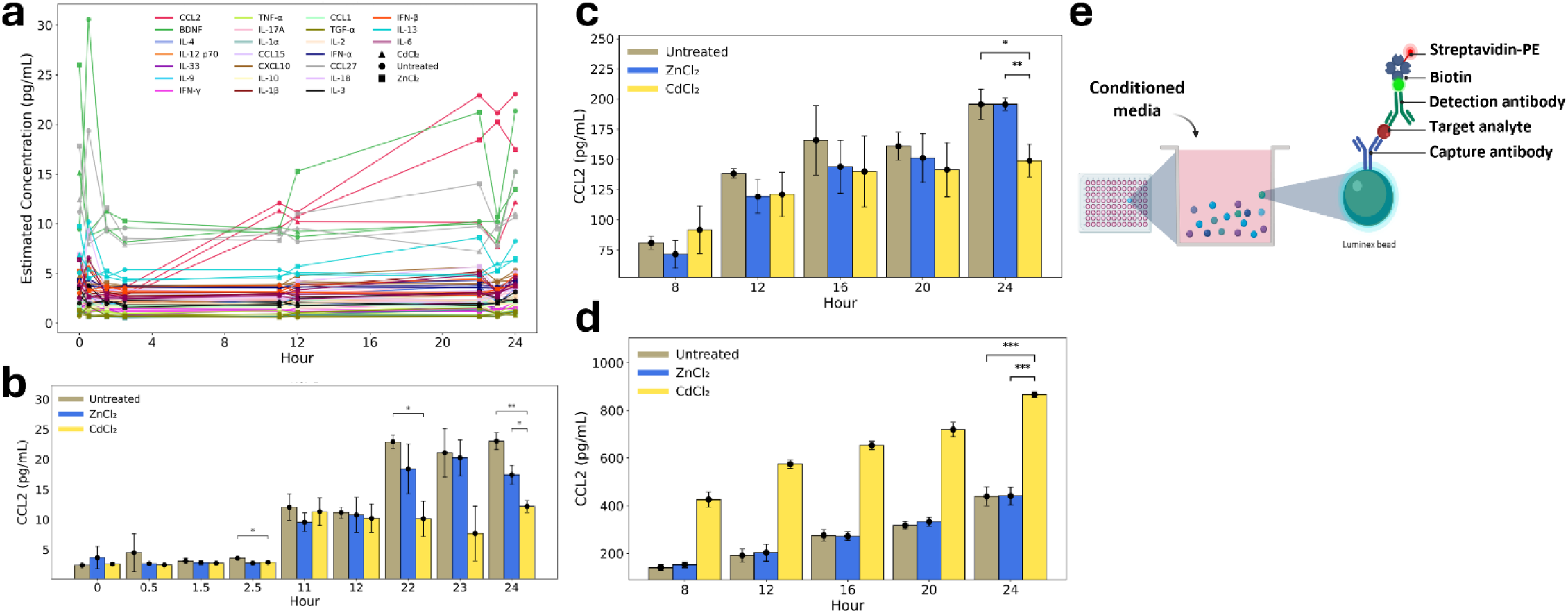
Detection of cytokines and chemokines in conditioned media of treated dcOrgs a, Multiplex ELISA screen of 24 cytokines and chemokines using conditioned media in a time course collection. **b,** Mean CCL2 concentrations (pg/mL) ± SD are plotted over time (hours) for 3 treatment conditions: untreated, ZnCl_2_, CdCl_2_ in a multiplex bead-based ELISA screen. Each bar represents the mean of 3 biological replicates ± SD. Statistical comparisons were performed using unpaired two-tailed student’s t-tests between each pair of conditions, followed by Benjamini-Hochberg correction. Asterisks indicate statistical significance of *P*: *P* < 1×10^-3^ (***), *P* < 0.01 (**), and *P* < 0.05 (*). **c-d,** Mean CCL2 concentrations (pg/mL) ± SD measured by an independent single-sandwich ELISA in dcOrgs **(c)** and U-87 MG **(d)**. **e,** Overview of the multiplex bead-based ELISA workflow for simultaneous detection of cytokines and chemokines.

We independently validated these findings by measuring CCL2 levels in dcOrgs, U-87 MG glioblastoma cells, and HEK293T cells to evaluate cell type-specific responses to CdCl_2_ exposure. Consistent with the initial findings, CCL2 secretion in CdCl_2_-treated dcOrgs decreased 1.2-fold relative to both untreated samples (*P* = 0.012) and ZnCl_2_-treated samples (*P* = 4.9×10^-3^) after 24 hours (Fig. 4c). In contrast, and consistent with previous reports, CCL2 increased 2-fold in CdCl_2_-treated U-87 MG cells relative to untreated (*P* = 1×10^-4^) and ZnCl_2_-treated samples (*P* < 1×10^-4^; Fig. 4d). CCL2 was detected at low levels in HEK293T cells under all conditions tested (Fig. S9). These results demonstrate that CCL2 responses to CdCl_2_ exposure vary across cell types, potentially reflecting differences in cellular composition and tissue context. Unlike immortalized glioblastoma cells, dcOrgs contain heterogeneous neuronal and glial populations that more closely model the developing cerebral cortex, potentially producing inflammatory responses distinct from those of tumor-derived cells. In addition, the high throughput proteomic screen confirmed that secreted CCL2 levels were reduced in CdCl_2_-treated media, consistent with the results obtained from the independent ELISA assay (Fig. S10).

### Evaluate findings in an independent batch of dcOrgs from the same donor

Batch effects are commonly reported in 3D cerebral organoid models^66^. Therefore, to assess the reproducibility of our findings, we replicated the majority of our experiments using an independently generated dcOrgs batch from the same iPSC donor, hereafter referred to as Batch 2.

Transcriptomic analysis identified 260 upregulated and 10 downregulated genes following CdCl_2_ exposure (Fig. 5a). Although fewer DEGs were detected than in Batch 1, the top upregulated genes were largely consistent between batches, including *SLC30A1, HMOX1, MT1F, MT1X, MT2A, MT1E, HSPA1B, SLC30A2, HSPA1A,* and *ACTN2.* GO enrichment analysis of Batch 2 bulk RNA-seq data highlighted pathways associated with cellular response to CdCl_2_ exposure, including responses to Cd^2+^, metal ion homeostasis, and monoatomic cation homeostasis (Fig. 5b). Compared with Batch 1, both batches shared enrichment of pathways related to ion homeostasis, with additional overlap in terms associated with the neuronal cell body, responses to misfold or unfold proteins, and response to decreased oxygen levels.

**Figure 5.**
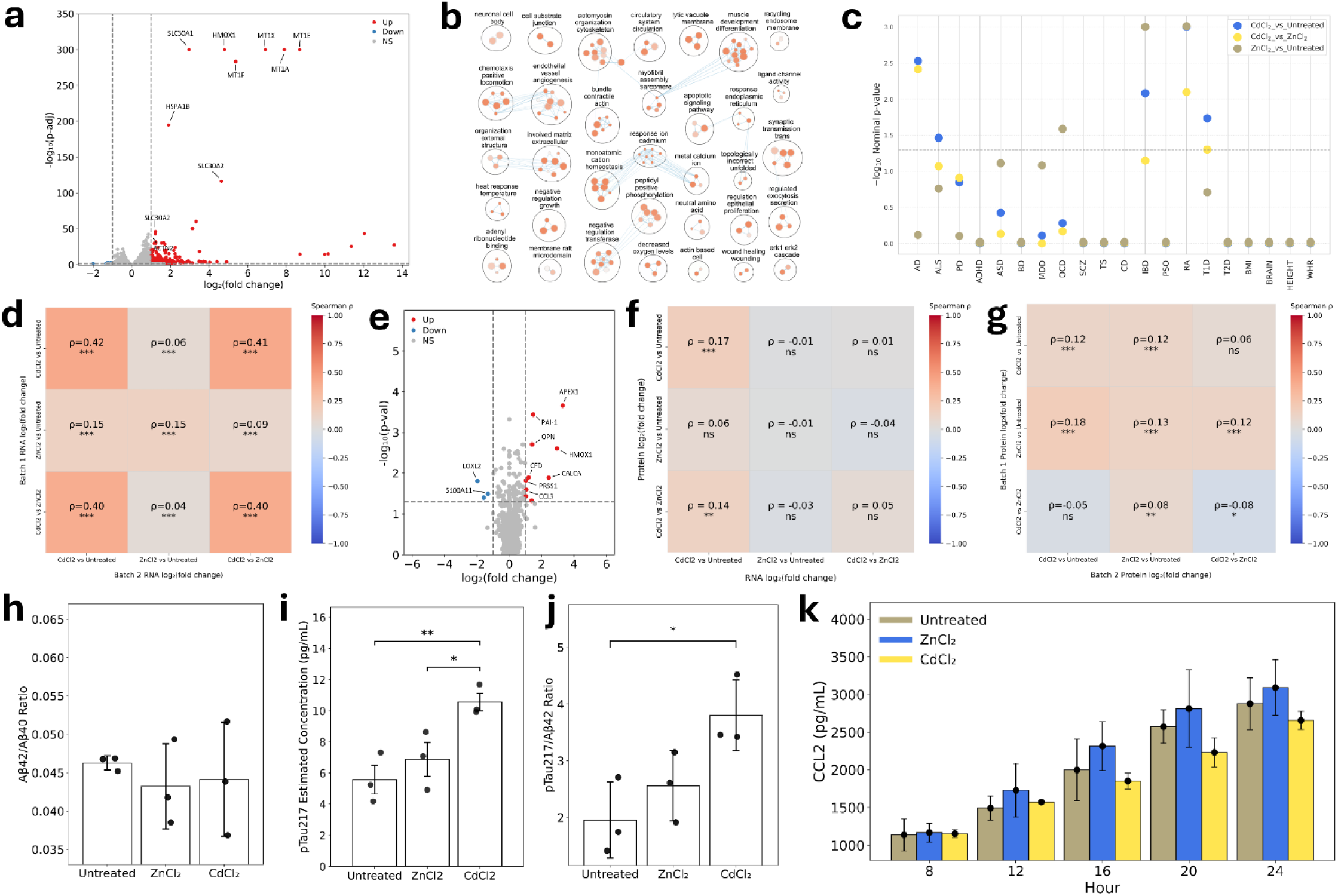
Evaluation of batch effect in dcOrgs a, Volcano plot of DEGs in CdCl_2_-treated versus ZnCl_2_-treated Batch 2 dcOrgs. **b,** GO enrichment analysis of genes upregulated by CdCl_2_ relative to ZnCl_2_. **c,** Dot plot showing GSEA *P*-values for GWAS-associated disease gene sets across the three pairwise comparisons. **d,** Correlation of Batch 1 and Batch 2 RNA log_2_ fold changes for overlapping genes across the three pairwise comparisons. Spearman’s ρ and *P*-values are shown. **e,** Volcano plot of differentially expressed proteins for CdCl_2_-treated vs. ZnCl_2_-treated Batch 2 dcOrgs. **f,** Correlation of Batch 2 protein and RNA log_2_ fold changes across the three pairwise comparisons. **g,** Correlation of Batch 1 and Batch 2 protein log_2_ fold changes for overlapping proteins across the three pairwise comparisons. **h-j,** Mean ± SD of Aβ42/40 ratio **(h)**, pTau217 concentration **(i)**, and pTau217/Aβ42 ratio **(j)**. **k,** Mean ± SD CCL2 concentration measured by independent single-sandwich ELISA in Batch 2 dcOrgs.

GSEA revealed significant enrichment of AD-associated gene sets in CdCl_2_-treated samples relative to ZnCl_2_-treated (*P* = 4×10^-3^) and untreated samples (*P* = 3×10^-3^) (Fig. 5c). Similarly, ALS-associated signatures were also enriched in CdCl_2_-treated versus untreated samples (*P* = 0.03), although not as stronger than in Batch 1. Inflammatory disease-associated signatures, including IBD, RA, and T1D, were consistently enriched across both batches, with varying magnitudes. Furthermore, transcriptomics profiles were positively correlated between batches for both the CdCl_2_-treated versus ZnCl_2_-treated comparison (ρ = 0.4, *P* < 1×10^-3^) and CdCl_2_-treated versus untreated comparison (ρ = 0.42, *P* < 1×10^-3^; Fig. 5d), whereas the ZnCl_2_ versus untreated comparison showed a weaker correlation (ρ = 0.15, *P* = 6×10^-71^). Collectively, these results support the reproducibility of the CdCl_2_-induced transcriptional response across independently generated dcOrgs batches.

High-throughput proteomic analysis of Batch 2 identified fewer differentially expressed proteins than Batch 1, with 10 upregulated and 3 downregulated proteins (Fig. 5e, Table S9). Nevertheless, several upregulated proteins were shared between batches, including APEX1, HMOX1, and PAI-1. Batch 2 transcriptomic and proteomic profiles showed significant but weak correlations for CdCl_2_-treated versus ZnCl_2_-treated comparison (ρ = 0.14, *P* = 1×10^-3^) and CdCl_2_-treated versus untreated comparison (ρ = 0.17, *P* = 1×10^-4^; Fig. 5f). Cross-batch proteomic correlations were low across all three comparisons (ρ = 0.12, ρ = −0.08, and ρ = 0.13; Fig. 5g).

Secretome analyses showed no significant changes in secreted Aβ42 or Aβ40 levels at 24 hours after exposure across the three conditions (Fig. 5h). In contrast, secreted pTau217 was markedly increased in CdCl_2_-treated samples relative to both ZnCl_2_-treated and untreated samples, resulting in a significantly elevated pTau217/Aβ42 ratio (Fig. 5i, 5j). Consistent with Batch 1, CdCl_2_ exposure reduced secreted CCL2 levels by 14% relative to ZnCl_2_ after 24 hours; however, this effect was less pronounced and did not reach the statistical significance observed in Batch 1 (Fig. 5k).

## Discussion

In this study, we demonstrated that CdCl_2_ exposure in human dcOrgs cultures induces hallmark AD-associated molecular phenotypes, including altered phosphorylated tau and Aβ levels as well as transcriptomic signatures consistent with AD pathology. Besides these, the bulk RNA-seq results reveal widespread transcriptional remodeling characterized by robust upregulation of stress-responsive, metal detoxification, and DNA damage response genes. Pathway enrichment analyses further identified significant perturbations in ion transport, synaptic signaling, and neuroimmune-related pathways. Single-cell transcriptomic analysis revealed substantial perturbations induced by CdCl_2_ exposure in dcOrgs, with several cluster-dependent responses identified. Notably, the analysis highlighted key metal detoxification genes associated with the emergence of distinct cellular clusters following exposure.

At the secretome level, we identified distinct changes following CdCl_2_ exposure, including increased levels of proteins implicated in AD pathology. Specifically, CdCl_2_ exposure increased the secretion of PAI-1 and MMP-1, both of which have been reported to be elevated in AD and associated with processes relevant to AD pathogenesis, including impaired proteolytic clearance of Aβ, astrocyte senescence, neuroinflammation, and blood-brain barrier dysfunction^57,58,59,60,61,62^. In addition, we observed a significant reduction in secreted CCL2 levels in CdCl_2_-treated samples, suggesting that Cd exposure alters neuroimmune signaling pathways relevant to AD pathology. Together, these proteomic changes further support the effect of CdCl_2_ exposure on AD-relevant cellular and molecular processes in dcOrgs. We found that the secretome and downstream effects, such as inflammatory profiles induced by CdCl_2_, vary not only from one cell line to another but also from batch to batch of dcOrgs, depending on cell composition and cellular state. Further studies are needed to determine the primary drivers of the observed decrease in CCL2 secretion within the heterogeneous dcOrg population. It is also worth noting that, although CCL2 is drastically decreased in one batch of dcOrgs, the magnitude of this decrease may not be fully replicated in other batches. Therefore, studies of inflammatory profiles should include a range of donors and multiple batches to capture the variability in cytokine and chemokine responses following CdCl_2_ exposure.

Nevertheless, hallmark AD signatures, including transcriptomic profiles and key biomarkers such as secreted pTau217, were consistently observed across independent dcOrgs batches. In our study, both secreted pTau217 and pTau181 significantly increased following CdCl_2_ exposure, whereas pTau262 remained unchanged, suggesting site-specific effects of CdCl_2_ on tau phosphorylation. Among the three pTau species, pTau217 was detected at the highest concentration, consistent with its utility as a robust biomarker of AD and predictor of amyloid pathology^67,68^. Beyond the concentration of pTau217, the proportion of pTau217 relative to the total tau, has emerged as an important biomarker for AD and provides additional information regarding disease progression and the timing of AD symptom onset^42^. We saw CdCl_2_ exposure increased the proportion of pTau217 relative to total tau. However, because both pTau217 and total tau concentrations increased following CdCl_2_ exposure, the elevated proportion may reflect increased overall tau secretion and, consequently, greater detection of phosphorylated tau, rather than indicating that tau hyperphosphorylation is the primary driver of the observed AD-related pathology. Together, these findings demonstrate that Cd exposure alters cellular function and AD-relevant molecular phenotypes, including tau-associated biomarkers.

Despite these strengths, our study does have limitations. The CdCl_2_ concentrations used here exceed typical environmental exposures *in vivo*, which may accentuate observed molecular changes. Future work could explore chronic exposure to lower concentrations over extended periods to more closely mimic physiological conditions. Even though single-cell RNA-seq data demonstrates a clear transcriptional effect of CdCl_2_ on the cellular population, the separation of clusters within the same exposure condition may reflect heterogeneous cellular responses, potentially representing different cell states or stages of adaptation to Cd-induced stress. Therefore, further investigation is required to validate this and to precisely characterize the cell-state transitions and cell type-specific effects associated with CdCl_2_ exposure. In addition, our dcOrgs are derived from cerebral organoids, which mirror a fetal-like brain; therefore, the use of dcOrgs to study neurodegenerative disease may not fully recapitulate the disease context of an aging brain. Nevertheless, this study presents a way to model AD in dcOrgs through treatment with CdCl_2_.

Amid increasing efforts to develop *in vitro* models that more faithfully emulate key aspects of human brain aging and disease, cerebral organoids have been exposed to diverse pathological stressors, including Zika virus infection to induce AD-related pathological features^69^, proton-based ionizing radiation to model the acute cellular effects of low-to-moderate-dose radiation in the human brain^70^, and lipopolysaccharide or D-galactose to induce neuroinflammation or aging phenotypes, respectively^71^. In this context, our findings highlight the utility of CdCl_2_-treated dcOrgs as a novel and complementary *in vitro* platform for investigating molecular mechanisms underlying AD pathology. This system offers a tractable and scalable approach to interrogate disease mechanisms and can be leveraged for systematic screens to identify potential therapeutic candidates. High-throughput strategies, including pharmacological perturbations or genetic manipulation via CRISPR and other library-based approaches, can now be applied to test potential interventions that modulate AD biomarkers or transcriptomic signatures with this platform. Beyond modeling environmental contributions to AD, future studies can integrate genetically defined dcOrgs carrying AD-associated risk variants, such as *APOE4* versus *APOE3*, to investigate gene-environment interactions and how genetic background modulates Cd-induced pathology. Moreover, the multi-omic data generated in this study provide a resource to explore the broader neurotoxic effects of Cd, which may extend to other neurodegenerative diseases such as ALS. Overall, our results establish CdCl_2_-treated dcOrgs as a flexible and scalable human neural model for investigating AD-associated molecular pathology, evaluating environmental contributions to neurodegeneration, and enabling high-throughput testing of potential therapeutic strategies.

## Materials and Methods

### Standard Protocol Approval

Research involving human-derived samples and data was conducted in accordance with protocols approved by the Institutional Review Board (IRB) and Institutional Biosafety Committee (IBC) of UMass Chan Medical School.

### Source of hiPSCs and dcOrgs

The control donor hiPSC line used in our study is the PGP1 hiPSC that was kindly provided by Professor George Church’s lab and had been extensively characterized^72,73,74,75,76^. We differentiated cerebral organoids using the Lancaster protocol^77^ for 5 months, followed by dissociation and passaging for a month, as previously described^36^. We used a stock of our PGP1 dcOrgs to enable passaging for large quantities of human *in vitro* cells for our assays^36^. In this study, dcOrgs derived from the same donor and batch of organoid differentiation but subjected to independent exposures were considered biological replicates.

### Heavy metal concentration titration

Anhydrous CdCl_2_ (ThermoFisher 315270050) and ZnCl_2_ (Sigma-Aldrich 208086) are reconstituted with Ambion DEPC-Treated Water (ThermoFisher AM9922). Cells were exposed to 2 mL of media containing CdCl_2_ at concentrations of 5.5, 11, 16, 22, 33, 44, and 55 µM (approximately 1-10 µg/mL) or to 2 mL of media containing the corresponding concentrations of ZnCl_2_. At 24 hours post-exposure, cells were washed with 1× HBSS (Gibco #14025092) and pelleted at 300 × g for 10 min. Cell pellets were stained with Calcein Blue AM (Cayman Chemical #20637) at a working concentration of 100 nM for 20 min at room temperature, protected from light. Stained cells were washed once with 1× HBSS and analyzed by flow cytometry.

### Heavy metal exposure

A concentration of 22 µM of CdCl_2_ and ZnCl_2_ was used to treat the dcOrgs. Cells were treated for 24 hours with 2 mL of media containing heavy metal before downstream experiments.

### List of antibodies used

For experiments comparing dcOrgs exposed to DPBS, ZnCl_2_, or CdCl_2_, cells were stained using antibody concentrations diluted as described as follow. The Aβ and tau antibodies used in our study were at 1:50 dilutions or otherwise stated and included Alexa Fluor 647-conjugated Aducanumab (Novus Biologicals FAB9710R-100UG), Alexa Fluor 647-conjugated Solanezumab (Novus Biologicals FAB9919R), Alexa Fluor 647-conjugated pTau181 (Abcam ab309970) at a 1:1000 dilution, and pTau217 (Cell Signaling Technology 51625) with Alexa Fluor 647-conjugated donkey anti-rabbit IgG as the secondary antibody (BioLegend 406414).

Isotype controls in our study were used at a matched final concentration with the working antibodies. Controls used are Alexa Fluor 647-conjugated rabbit IgG (Bioss Antibodies bs-0295P-A647), Alexa Fluor 647-conjugated mouse IgG1 kappa (Novus Biologicals IC002R).

### Flow cytometry

Cells were washed with 1× DPBS and pelleted into 1.5 mL microcentrifuge tubes. Each cell pellet was resuspended in 100 µL of 1× DPBS with 1:500 Zombie Violet (BioLegend 423113) and incubated for 20 min at room temperature in the dark. Cells were then washed with 500 µL of cell staining buffer (BioLegend 420201). For intracellular antibodies, either 100 µL of 4% paraformaldehyde or 250 µL of Cytofix/Cytoperm fixation and permeabilization buffer (BD Biosciences 554714) were then added, and the cells were incubated at 4 °C for 20 min at 300 rpm, then washed once with 500 µL of permeabilization solution. For cell surface antibodies, the cells were then washed with 500 µL of cell staining buffer, then resuspended in 105 µL of cell staining buffer with 1:21 Human TruStain FcX (BioLegend 422301), followed by incubation at 4 °C for 20 min at 300 rpm. Each cell pellet was then resuspended in 50 µL of the respective buffer with 1:21 Human TruStain FcX and the antibody of interest, followed by incubation at 4 °C for 60 min at 300 rpm. After antibody labeling, each cell pellet was washed twice with 500 µL of Cell Staining Buffer, resuspended in 300 µL of Cell Staining Buffer and transferred to a 5 mL glass tube. We used a BD Biosciences FACSCelesta Cell Analyzer at the UMass Chan Medical School FACS core facility for our flow cytometry experiments. Using the FACSDiva software, a “usable cell” gate was drawn on the FSC-A/SSC-A plot to minimize the collection of debris, and 20,000 cells within the usable cell population were analyzed.

### Analysis of flow cytometry data

Raw FCS files were exported as CSV files and input into the previously published machine-based gating pipeline from our lab to gate for viable singlet cells and gate on Zombie Violet-A^36^. For each sample, the total number of live cells in the Alexa Fluor-647 channel was extracted and used to calculate the MFI. Each marker has three biological replicates, and the three MFI values were graphed. A two-tailed student’s t-test was used to determine the p-values for CdCl_2_-treated versus ZnCl_2_-treated samples and CdCl_2_-treated versus untreated samples.

### Intracellular CdCl_2_ staining for flow cytometry

Cells were stained for intracellular CdCl_2_ levels using Leadmium Green AM Dye (Invitrogen A10024). At 24 hours post-exposure to DPBS, ZnCl_2_, or CdCl_2_, cells were washed with 1× HBSS. Cells were stained with 0.4 ng/µL of Leadmium Green in 1× HBSS while adherent for 30 min at 37 °C. After incubation, cells were washed once with 1× HBSS and cell pellets were collected. Each cell pellet was resuspended in 100 µL of 1× DPBS with 1:500 Zombie Violet (BioLegend #423113) for 20 min in the dark and analyzed by flow cytometry.

After the initial flow cytometry acquisition, 2.5 mM TPEN (Cayman Chemical #13340) was added to 100 µL of the remaining sample and incubated at room temperature for 5 min before a second round of flow cytometry acquisition.

### Leadmium Green Dye staining in dcOrgs for live-cell imaging

dcOrgs were seeded at a density of 104,000 cells/cm^2^ on a Matrigel-coated 96-well flat clear bottom black tissue culture treated plate (Corning #3904) with cerebral organoid differentiation media + ROCK inhibitor. After 24 hours, the media was refreshed with the cerebral organoid differentiation media without ROCK inhibitor. 48 hours after seeding, the dcOrgs were treated with 22 µM CdCl_2_, ZnCl_2_, or untreated for 24 h. dcOrgs were washed once with 1× HBSS and incubated with Leadmium Green Dye at 5 ng/μL (Thermo Fisher #A10024) for 30 min at 37 °C and 5% CO_2_. dcOrgs were then gently washed twice with 1× HBSS and imaged at 20x objective on an EVOS M7000 microscope (Thermo Fisher).

### Immunocytochemistry

dcOrgs were seeded as described above. 48 hours after seeding, the dcOrgs were treated with either 22 µM CdCl_2_, ZnCl_2_ or untreated for 24 h. dcOrgs were gently washed once with 1× DPBS (Thermo Fisher #14190235) and fixed with 10% normal buffered formalin (Fisher Scientific #57-35) for 20 min at room temperature, permeabilized with 0.25% Triton-X 100 (Sigma Aldrich #T8787-50ML) in DPBS for 30 min at room temperature and blocked with 5% Normal Donkey Serum (NDS) (Jackson ImmunoResearch #017-000-121) in 0.1% Tween 20 (Sigma Aldrich #P9416-50ML) in 1× DPBS for 1 h at room temperature. Primary antibodies were prepared in 1% NDS in 0.1% Tween 20 in DPBS and incubated at 4 °C overnight. Secondary antibodies were prepared in 1% NDS in 0.1% Tween 20 in DPBS and incubated at room temperature for 2 h. Primary antibodies used were anti-MAP2 (Synaptic Systems #188 006, 1:1000), anti-Tubulin β-3 (Biolegend #802001, 1:1000), anti-S100β (Synaptic Systems #287 004, 1:500), anti-Aquaporin 4 (Alomone Labs #AQP-004, 1:500), anti-6E10 (Thermo Fisher #MA5-48043, 1:200) and anti-AT8 (Thermo Fisher #MN1020, 1:100). Secondary antibodies used were Alexa Fluor 647 anti-Rabbit (Jackson ImmunoResearch #711-605-152, 1:400), Alexa Fluor 594 anti-Mouse (Jackson ImmunoResearch #715-585-151, 1:400), Alexa Fluor 488 anti-Guinea Pig (Jackson ImmunoResearch #706-545-148, 1:400) and Alexa Flour 647 anti-Chicken (Jackson ImmunoResearch #703-605-155, 1:400). dcOrgs were washed three times with 1× DPBS for 5 min between all the steps. dcOrgs were imaged at 20x objective on Keyence Fluorescent BZ-X microscope.

### Image acquisition and quantification for immunocytochemistry

All images for each experimental set were acquired under the same exposure settings on the same microscope. A custom written Fiji macro was used to analyze the images under the same parameters. Briefly, the Subtract Background function was used to reduce the background, followed by Gaussian Blur function to reduce non-specific masking of smaller specks. The mask for each image was made using one of the preset Threshold methods in Fiji. The marker intensity was quantified in the unblurred image using the mask.

### RNA extraction and bulk RNA-seq

Total RNA was extracted from the cell pellets using the PureLink RNA Mini Kit (ThermoFisher 12183018A) and treated with Ambion DNase I (ThermoFisher AM2222) to remove genomic DNA, following the manufacturers’ protocols. RNA samples were shipped overnight on dry ice to Psomagen for quantification, ribosomal RNA depletion, and library preparation using the Illumina Stranded Total RNA Ribo-Zero Plus Kit (20072063). Sequencing was performed on a NovaSeqX platform, generating 151 bp paired-end reads with a total yield of 40 million reads per sample.

### Bulk RNA-seq data processing

Paired-end sequencing reads from untreated, ZnCl_2_-treated, and CdCl_2_-treated samples were assessed for quality using FastQC v0.11.9^78^ . Adapter sequences and low-quality bases were trimmed using Trimmomatic v0.32^79^. Trimmed reads were aligned to the human reference genome (GRCh38, primary assembly) using STAR v2.7.8a^80^, with a genome index built from the Ensembl GRCh38.113 GTF annotation. Alignment was performed with default STAR parameters, outputting coordinate-sorted BAM files. Gene-level read counts were quantified from aligned BAM files using featureCounts (Subread v1.6.2)^81^ in paired-end mode, restricted to protein-coding genes.

### Differential expression analyses

Differential expression analysis was performed using DESeq2 v1.38.0^82^. Genes with raw counts ≥10 in at least 3 samples were retained. A DESeq2 dataset was constructed with a design of ∼ batch + condition, where condition (untreated, ZnCl_2_, CdCl_2_) was the primary variable of interest and sequencing batch was included as a covariate to account for batch effects. Differential expression was modeled using the standard DESeq2 negative binomial generalized linear model. All pairwise comparisons between conditions were tested with log_2_ fold changes shrunk using the “normal” shrinkage estimator where an equivalent model coefficient was available. Results were ranked by adjusted *P*-value (Benjamini-Hochberg) and exported per pairwise comparison.

### GO enrichment map

DEGs between CdCl_2_ and ZnCl_2_ are ran through the g:Profiler program, using KEGGS source pathway specifically^83^. After that, the significant GO pathways are filtered for specificity with parameters of pathways to have term size greater than 15 and less than 500. Results are input in the EnrichmentMap feature of Cytoscape_v3.10.3 software^84^. AutoAnnotation is used to group pathways with similar functions and present nodes between clusters that are connected.

### Gene lists from GWAS catalog and GSEA

Gene sets representing 21 common diseases were obtained from the NHGRI-EBI GWAS Catalog^53^ in June 2025 (Table S4). Gene set enrichment analysis was performed using GSEA v4.4.0^54,55^ to assess the enrichment of GWAS-associated genes among DEGs ranked in descending order by stat values. Analyses used 1,000 permutations and a weighted enrichment statistic.

### scRNA-seq library preparation and sequencing

We prepared three biological replicates for each condition (untreated, ZnCl_2_, and CdCl_2_-treated dcOrgs). A single-cell suspension containing 15,000 cells from each sample was barcoded using the SimpleCell 3′ Gene Expression Assay (CS Genetics, 1000132) according to the manufacturer’s protocol^63^. cDNA from each sample was quantified, and 2.5 nM of cDNA from each sample was pooled and submitted for 150 bp paired-end sequencing on the DNBSEQ T7 platform, yielding a total of 2,862,207,476 reads and an average of 99,828 raw reads per cell.

### scRNA-seq data processing, alignment and sample deconvolution

Data processing, alignment, and count matrix generation were performed using the Nextflow scRNA-seq pipeline^63^. Filtered count matrices output from the pipeline were used for downstream analyses. Single-cell RNA-seq data from nine samples were analyzed using Seurat v4^85^. Genes detected in fewer than 3 cells were excluded, and cells with fewer than 200 genes or greater than 20% mitochondrial transcripts were removed. Cells with 200-6,000 detected genes were retained. Data were log-normalized, scaled, and subjected to PCA; the first 15 principal components were used for clustering based on elbow-plot inspection. Cells were clustered using a shared nearest-neighbor graph and Louvain algorithm at a resolution of 0.5 and visualized by UMAP.

For pseudobulk analysis, gene-level counts were generated from deduplicated BAM files using featureCounts (Subread v1.6.2)^81^. Raw counts were summed across cells within each sample and cluster or predefined cluster combination, excluding groups with insufficient cell numbers. Differential expression analysis and GSEA of the pseudobulk data were performed as described above.

### Media collection for ELISA assays and high-throughput proteomics screen

Cell culture media from each condition were collected at the following time points: 0, 0.5-, 1.5-, 2.5-, 10-, 11-, 22-, 23-, and 24-hours post-exposure. Samples were centrifuged at 500 × g for 5 min to remove cell debris, and the media was collected and stored at −80 °C until further analysis. Conditioned media used for ELISA assays and high-throughput proteomics screen had no more than three freeze-thaw cycles.

### High-throughput proteomic analysis

Cell culture media samples were shipped overnight on dry ice to Nomic Bio for high-throughput proteomic profiling using the Nomic Omni 1,000 Target Library platform^56^. Protein concentrations were estimated according to the published method^56^.

### Multiplex cytokine and chemokine ELISA assay

Cytokine and chemokine levels from the conditioned media were measured using a customized multiplex ELISA panel (Assay Genie HUAMPCUSTM), following the manufacturer’s protocol. Fluorescence readouts (PE and APC) were acquired on a FACSCelesta flow cytometer equipped with an HTS loader (BD Biosciences). Raw FCS 3.0 files were processed using FCAP Array Software v3.0 (BD Biosciences) to generate standard curves and calculate the concentration of each analyte in the media.

### Single-plex ELISA assay

CCL2 and total Tau levels were measured using Human MCP-1 ELISA Kit (Invitrogen BMS281) and LegendMax Human Total Tau ELISA Kit (BioLegend 449207) following the manufacture’s protocol. All samples were run in technical duplicates. Samples absorbance was measured at 450 nm on SpectraMax iD3 Instrument (Molecular Devices). The standard curve was created by fitting the OD450 of the standards on a 4PL curve.

### MSD assay

Levels of Aβ42, Aβ40, and Aβ38 were simultaneously measured from the same sample using V-plex Aβ peptide Panel 1 (Meso Scale Discovery K15199E) following the manufacturer’s protocol. Plates were read on a MESO QuickPlex SQ 120MM instrument (Meso Scale Discovery). The standard curve was created by fitting the readouts of the standards on a 4PL curve.

### Multiplex phosphorylated tau proteins ELISA assay

Levels of pTau217, pTau262, and pTau181 were measured from LEGENDplex Human Phospho-Tau Panel (BioLegend 741507) following the manufacturer’s protocol. Plates were read on BD Biosciences FACSCelesta Cell Analyzer with High Throughput Screen Loader at the UMass Chan Medical School FACS core facility. Raw FCS files were input into Qognit (BioLegend) to extract the estimated concentration of pTau217, pTau262, and pTau181.

### Schematic figures

All schematic figures in this manuscript were created using BioRender.

## Acknowledgements

We thank all members and steering committee members, as well as the National Institutes of Health (NIH) intramural and extramural scientists of the TOX-AD Consortium, for their constructive feedback on this research. This study was supported by NIH grants U01AG088673 (PI: Y.C.), R01AG083881 (PIs: E.T.L. and Y.C.), R01AG082362, and R01AG083941 (PI: J.T.C.W.); the Alzheimer’s Association grant AARGA-26-1666227 (PI: Y.C.); and UMass Chan Medical School startup funds (PIs: E.T.L. and Y.C.).

## Author contributions

**Khanh Tran:** Conceptualization, Data Curation, Formal Analysis, Investigation, Methodology, Validation, Visualization, Writing — original draft, Writing — review & editing. **Luyao Feng:** Investigation, Resources, Validation. **Rachit Shah:** Investigation, Methodology, Visualization. **Margareta Kurkela:** Investigation, Methodology, Visualization. **Tony Tuck:** Supervision, Project Administration, Writing — review & editing. **Julia TCW:** Supervision, Methodology, Funding Acquisition, Writing — review & editing. **Elaine T. Lim:** Supervision, Funding Acquisition, Project Administration, Writing — review & editing. **Yingleong Chan:** Conceptualization, Supervision, Funding Acquisition, Methodology, Project Administration, Writing — review & editing.

## Declaration of interests

The authors declare no competing interests.

## Data availability statement

Our scripts have been uploaded to the project GitLab page (https://gitlab.com/Rigel21/cadmium-dcorgs). Our bulk RNA-seq and scRNA-seq transcriptomic data are being uploaded to the AD Knowledge Portal.

## Notes

### Competing Interest Statement

The authors have declared no competing interest.

