## Supplemental Figures for "Cadmium exposure induces Alzheimer’s disease-associated pathology in human cerebral organoid-derived cultures"

**Figure S1. Cell viability in dcOrgs following heavy metal titration**

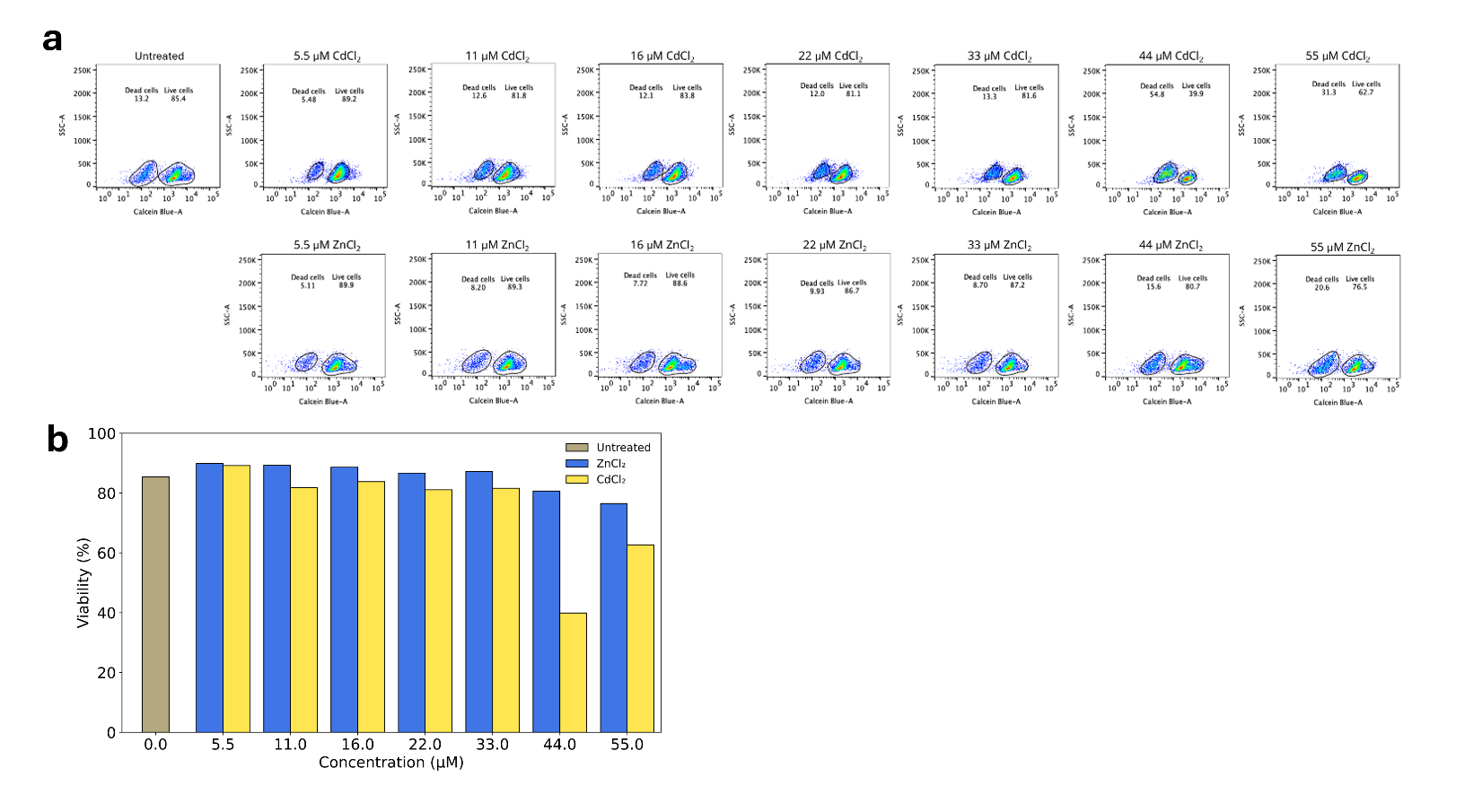

**a,** Flow cytometry scatter plots showing the percentages of Calcein Blue-positive (live) and Calcein Blue-negative (dead) cells across the dilution series. **b,** Bar chart showing individual condition measurements (untreated, ZnCl_2_, and CdCl_2_) per concentration group (µM) derived from flow cytometry gating.

**Figure S2. Detection of CdCl_2_ intracelullar uptake in dcOrgs**

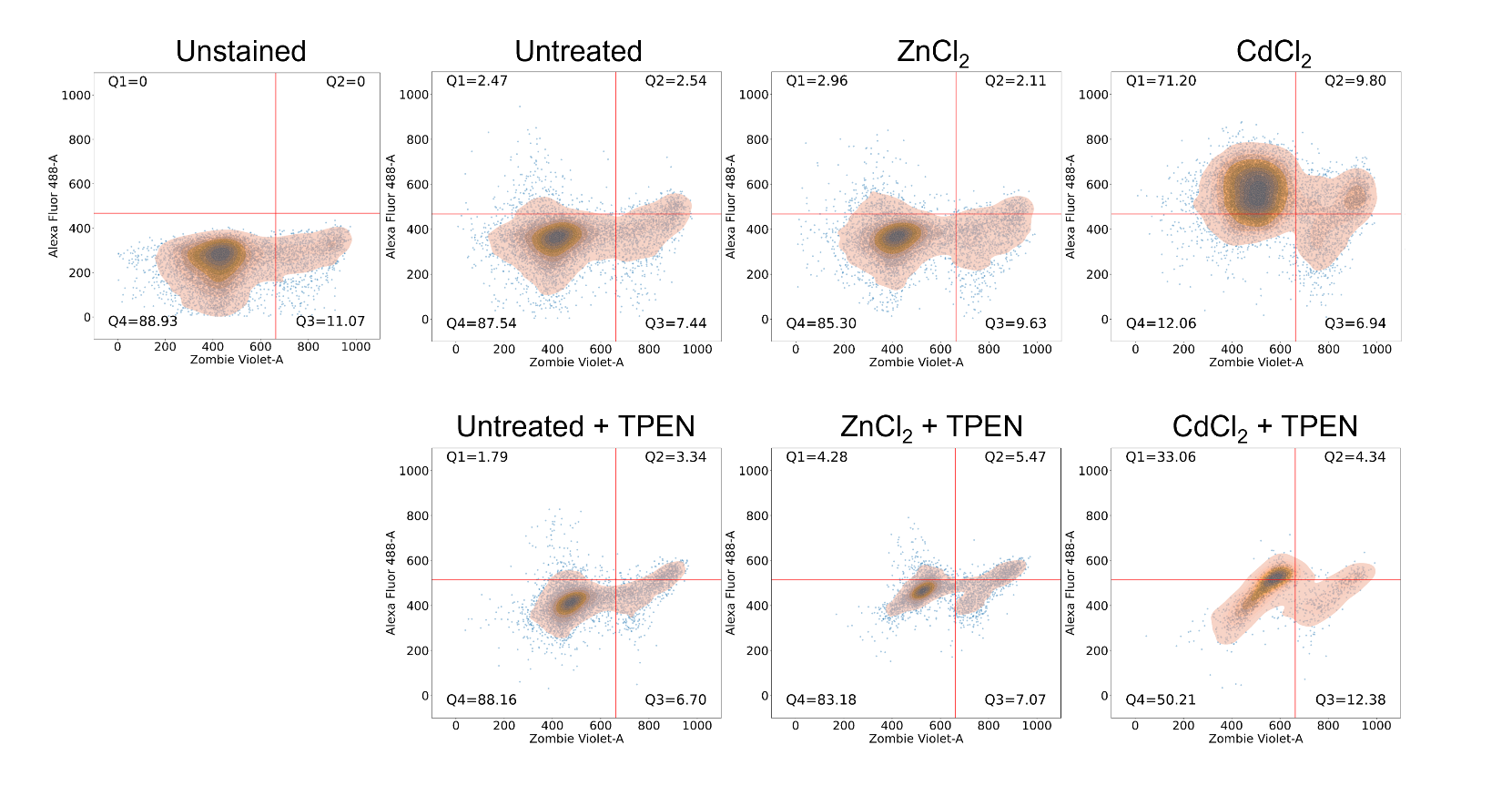

Flow cytometry scatter plots showing the percentage of Leadmium Green Dye-positive cells, measured on the Alexa Fluor 488 channel, under three exposure conditions in the presence or absence of the heavy metal chelator TPEN.

**Figure S3. Aβ42 levels in dcOrgs post-exposure with heavy metal**

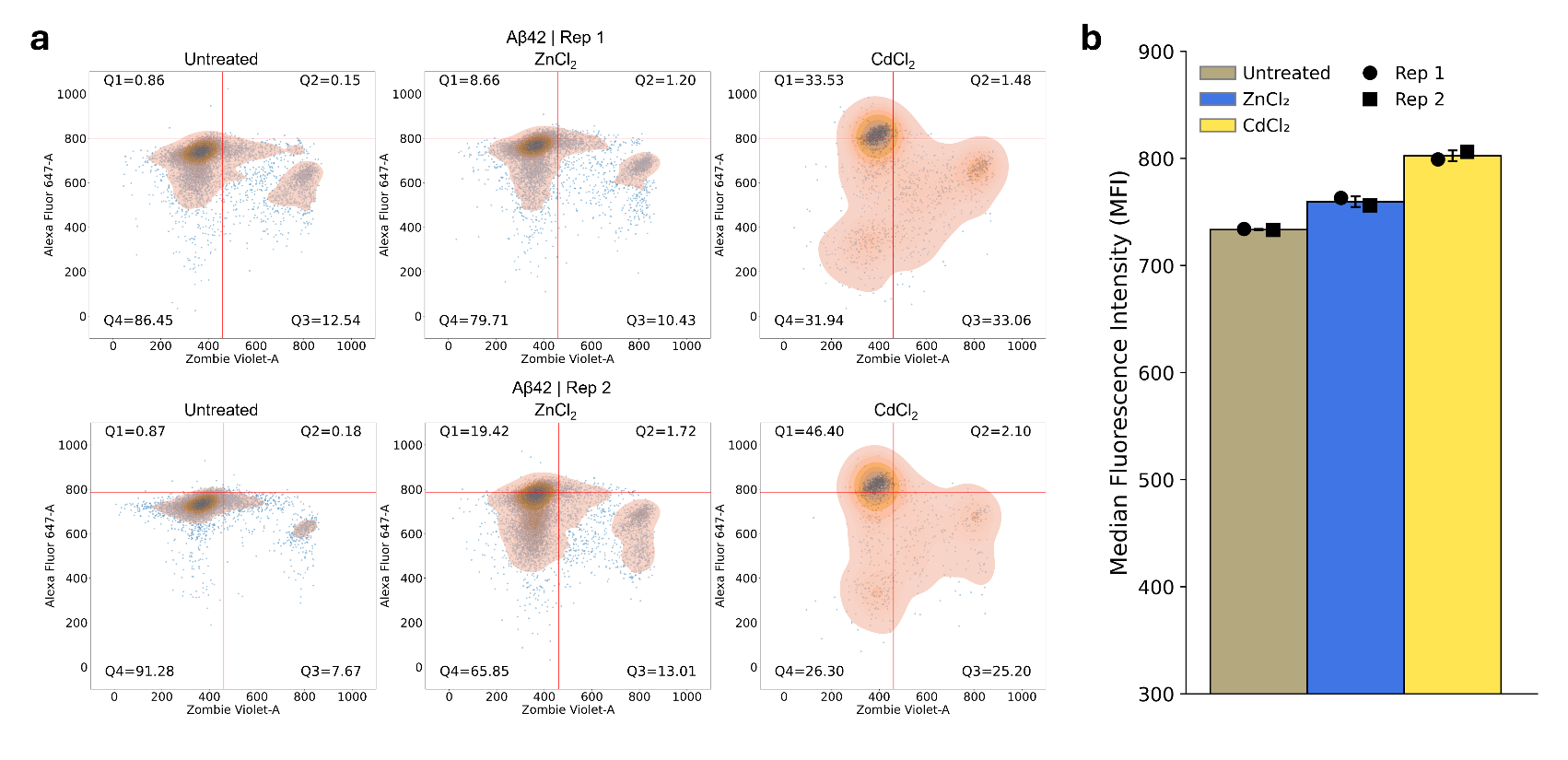

**a,** Flow cytometry scatter plots showing the percentage of cells in each quadrant based on Aβ42 (y-axis) and Zombie Violet dye (x-axis) across three exposure conditions in dcOrgs. **b,** MFI of Aβ42 marker measured across two biological replicates. Bars represent mean MFI ratio ± SD.

**Figure S4. Quantification of secreted phosphorylated tau proteins in untreated, ZnCl_2_-treated, and CdCl_2_-treated samples**

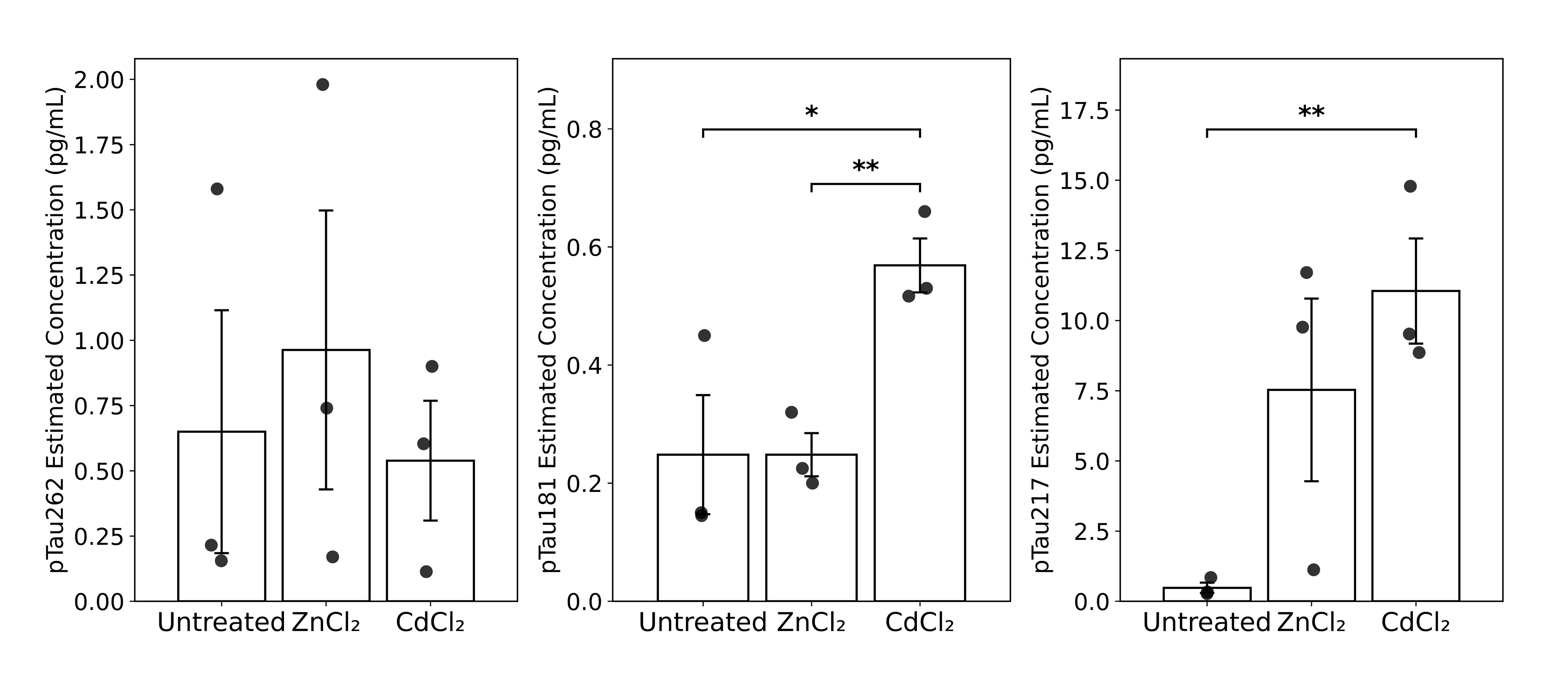

Bar graphs showing mean pTau262, pTau181, and pTau217 concentration in pg/mL from conditioned media that have been treated with DPBS (untreated), ZnCl_2_, and CdCl_2_. Each dot represents the mean of two technical replicates from one biological replicate. Statistical comparisons were performed using unpaired, two-tailed student's t-tests. Brackets indicate significant differences between conditions. Asterisks indicate statistical significance of *P*-values: *P* < 1×10^-3^ (***), *P* < 0.01 (**), and *P* < 0.05 (*).

**Figure S5. Differential gene expression analysis of CdCl_2_-treated versus untreated samples and ZnCl_2_-treated versus untreated samples**

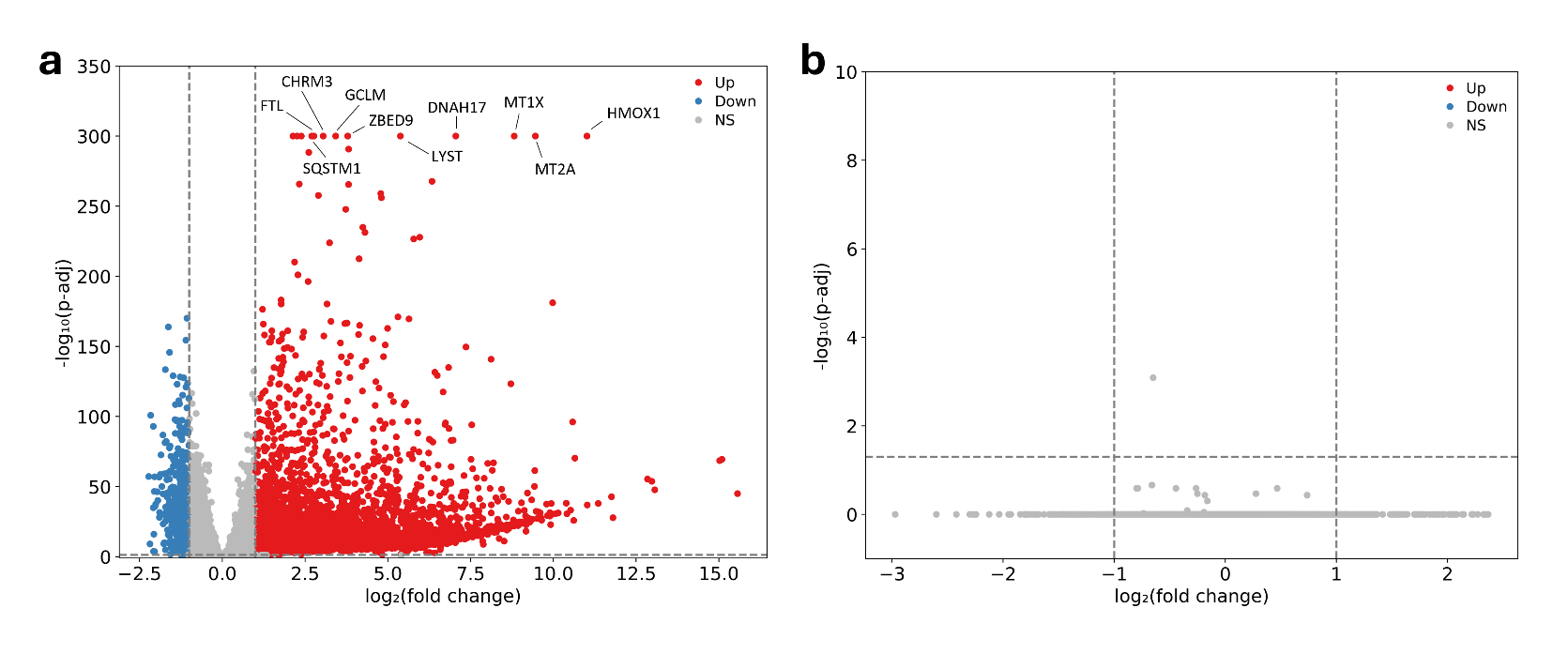

Volcano plot showing log_2_ fold change and -log_10_(*p*-adj) of genes comparing **a,** CdCl_2_-treated versus untreated samples. **b,** ZnCl_2_-treated versus untreated samples.

**Figure S6. Proteomics screen differentially expressed proteins analysis of CdCl_2_-treated versus untreated samples and ZnCl_2_-treated versus untreated samples**
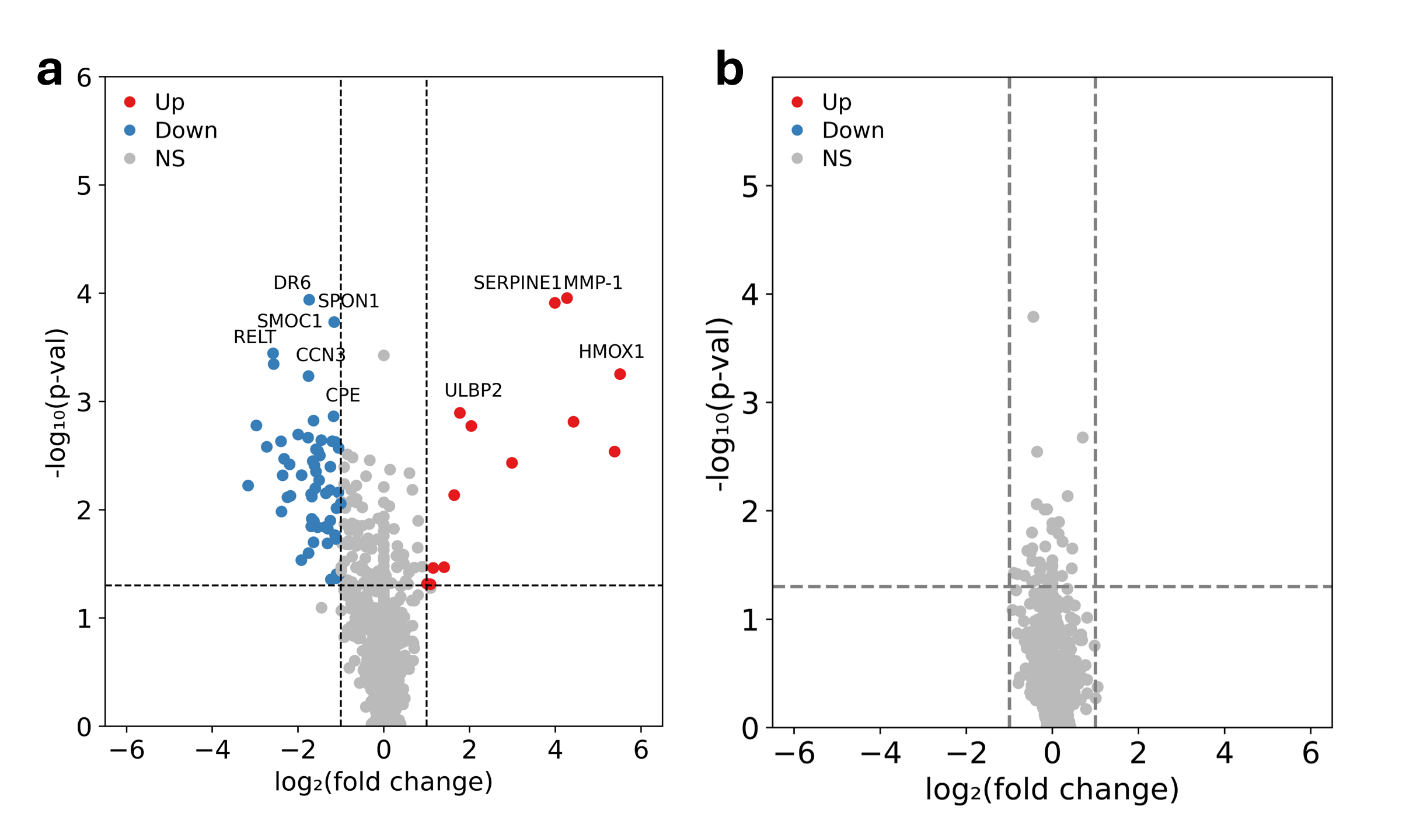

Volcano plot showing log_2_ fold change and -log_10_(*p*-val) of proteins comparing **a,** CdCl_2_-treated versus untreated samples. **b,** ZnCl_2_-treated versus untreated samples.

**Figure S7. Pseudobulk differential gene expression analysis of CdCl_2_-treated versus ZnCl_2_-treated samples**

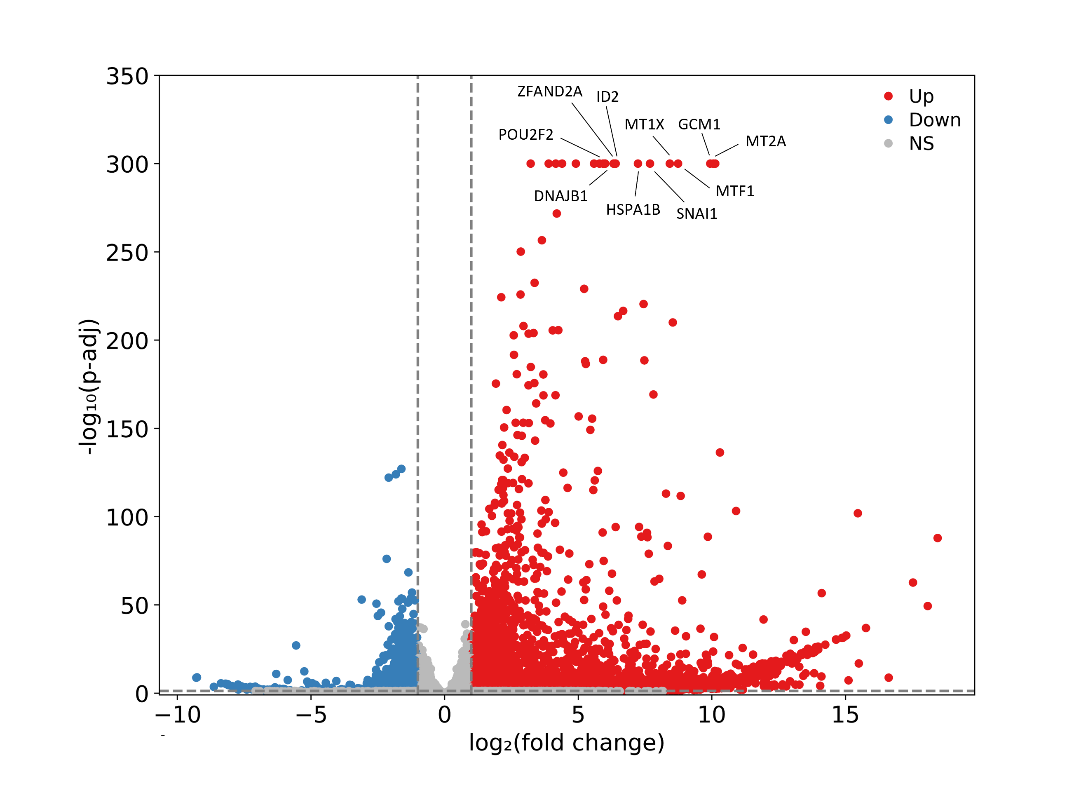

Volcano plot of pseudobulk DEGs in CdCl_2_-treated versus ZnCl_2_-treated samples.

**Figure S8. Pseudobulk GSEA of CdCl_2_-treated clusters versus ZnCl_2_-treated and untreated clusters**

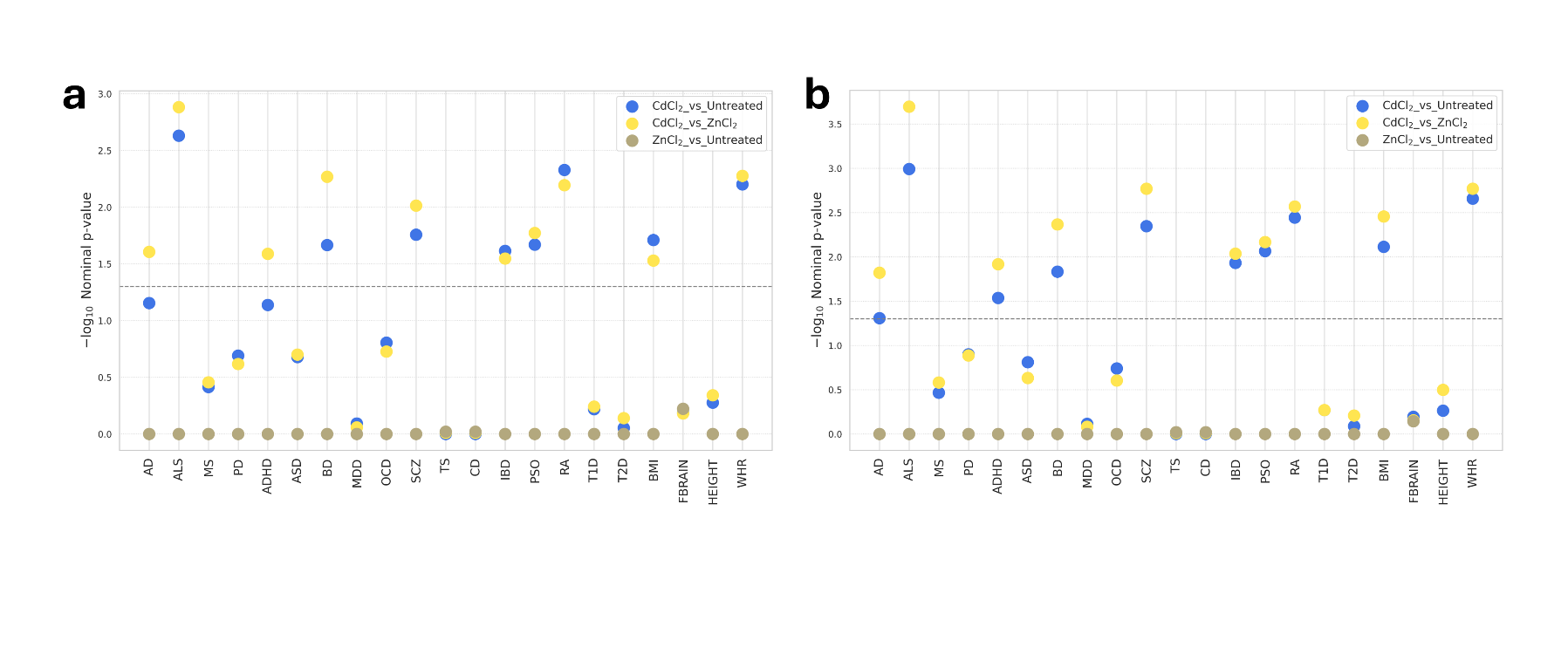

Dot plot showing -log_10_ nom *P* values from GSEA of GWAS-associated disease gene sets across three pairwise pseudobulk comparisons following exclusion of **a,** cluster 6-associated DEGs from CdCl_2_-treated samples. **b,** cluster 7-associated DEGs from CdCl_2_-treated samples.

**Figure S9. CCL2 quantification in HEK293T**

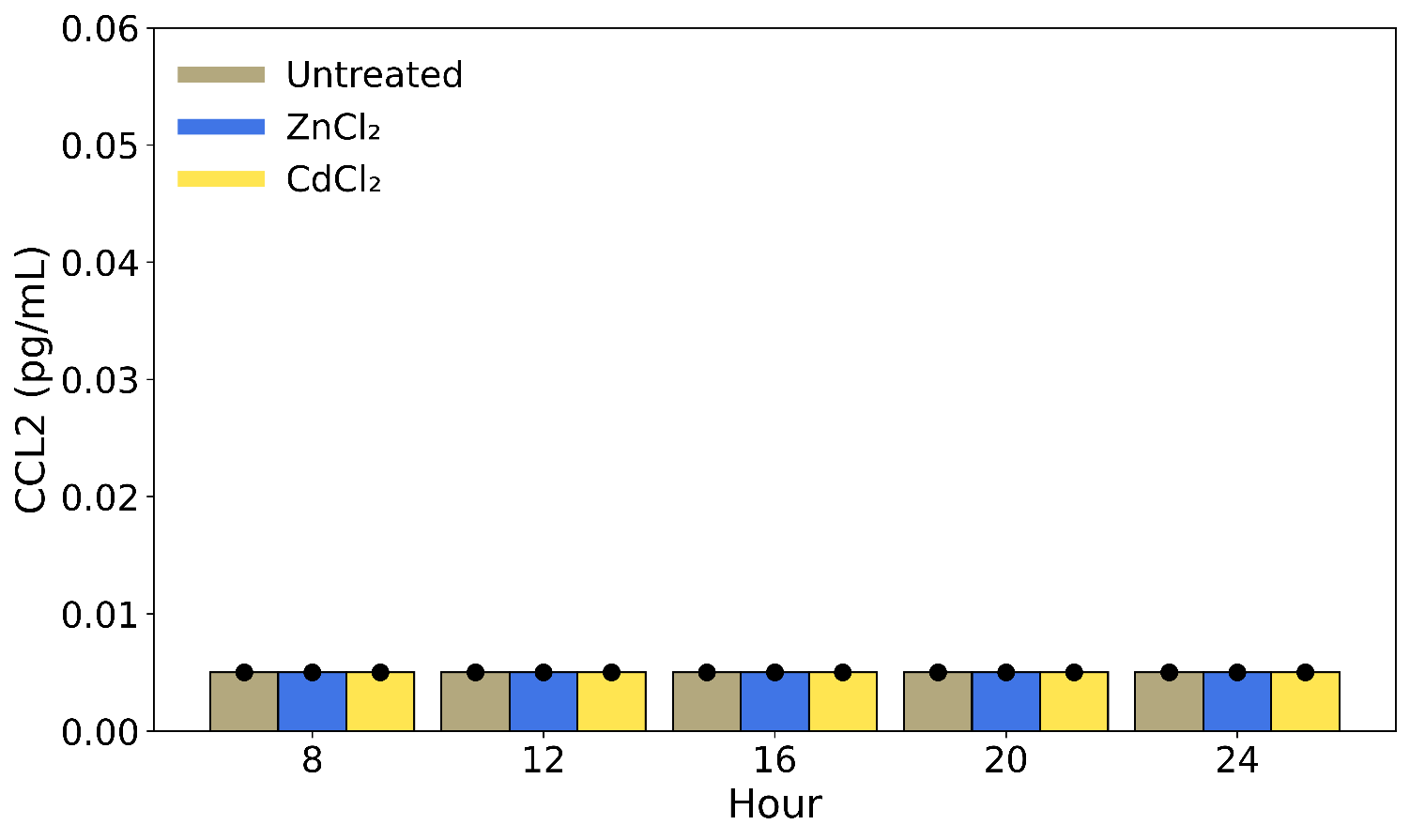

Mean CCL2 concentrations (pg/mL) in HEK293T cells, measured by an independent single-sandwich ELISA, are shown over time (hours) for three treatment conditions: untreated, ZnCl_2_, and CdCl_2_. Each bar represents the mean of three biological replicates ± SD.

**Figure S10. CCL2 concentration determined by high-throughput proteomic profiling**

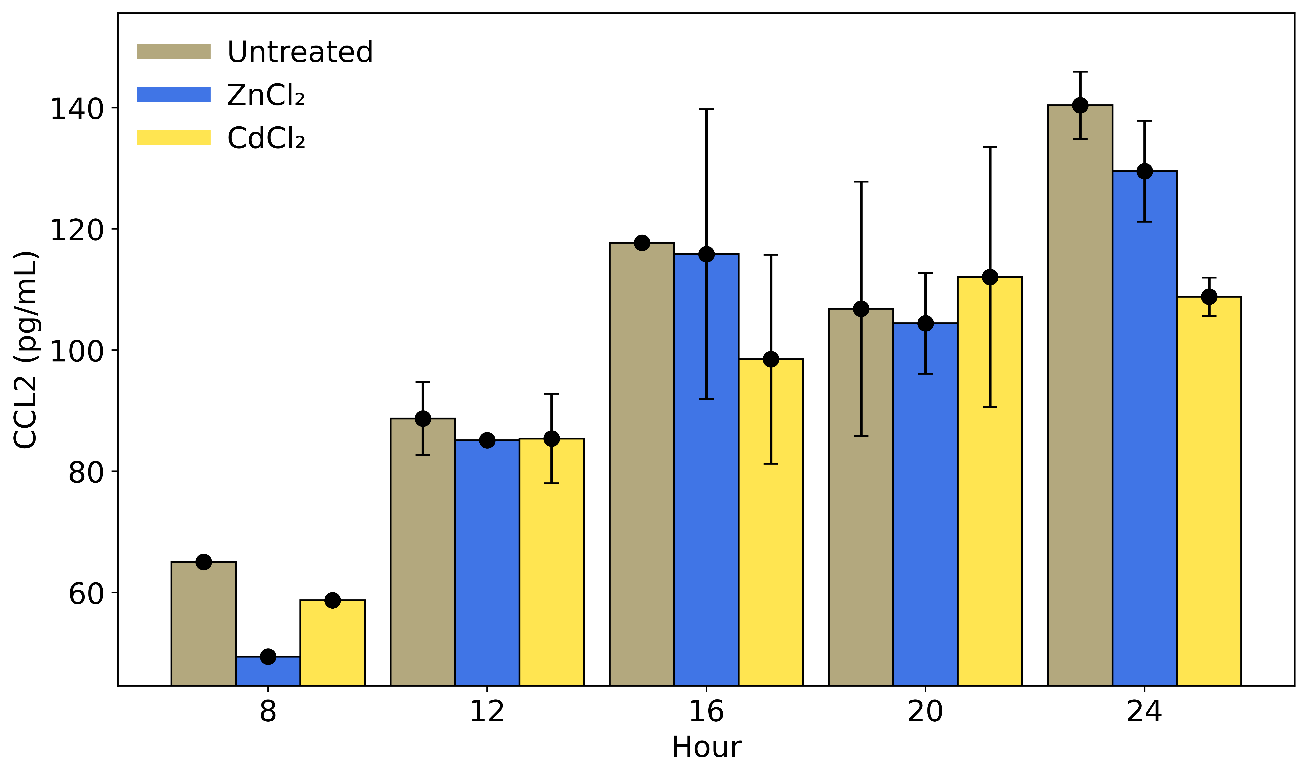

Bar plot showing the estimated concentration of CCL2 (pg/mL) in conditioned media treated with DPBS (untreated), ZnCl_2_, or CdCl_2_ across five time points.
